# An Extended Hydrogen-Bond Network Underpins MazF Endoribonuclease Activity

**DOI:** 10.64898/2026.12.15.774359

**Authors:** Bruno Di Geronimo, Shina Caroline Lynn Kamerlin

**Affiliations:** School of Chemistry and Biochemistry, Georgia Institute of Technology, 901 Atlantic Drive NW, Atlanta, GA 30332-0400, USA; School of Chemical and Biomolecular Engineering, Georgia Institute of Technology, 311 Ferst Drive, Atlanta GA 30332-0400, USA; Department of Chemistry, Lund University, Box 124, 22100 Lund, Sweden

**Keywords:** Endoribonucleases | MazF | Hydrogen-Bond Dynamics | RNA Cleavage | Biomolecular Simulations

## Abstract

The MazF toxin encodes a sequence-specific endoribonuclease that cleaves single-stranded RNA *in vivo*, playing an important role in mitigating DNA damage and reducing cell mortality, as well as playing a role in bacterial pathogenicity. Mechanistically, MazF lacks the histidine general acid/base motif observed in other ribonucleases (RNases), providing a mechanistic model for non-canonical transphosphorylation. However, the precise mechanistic details of MazF catalysis remain unresolved. Prior work has suggested an arginine-dependent proton relay mechanism to replace the canonical histidine; however, this would require the arginine p*K*_a_ to be substantively suppressed, which is unlikely in the presence of RNA. Here, we combined classical molecular dynamics (MD) simulations with hybrid quantum mechanical/molecular mechanical (QM/MM) MD and metadynamics simulations to characterize the mechanism of the wild-type MazF from *B*. *subtilis* (*Bs*MazF), as well as the active site T48A and distal H59A mutations, to probe the coupling between active-site preorganization and long-range dynamical effects. Our simulations suggest that transphosphorylation proceeds through a substrate-assisted multistep addition-elimination mechanism, in which the RNA substate assists its own cleavage by acting as a proton sink. This is facilitated by an extended solvent-mediated interaction network which couples the distal RNA-recognition residue H59 directly to T48 in the active site and ultimately the scissile phosphate. Finally, the T48A and H59A mutations modulate activity by disrupting active site preorganization and disrupting the active site water network. Taken together, these findings illustrate how MazF exploits substrate-assisted catalysis and organized solvent networks to cleave RNA, expanding the mechanistic repertoire available for RNA catalysis.

**Significance Statement:** MazF is a sequence-specific endoribonuclease that cleaves single-stranded RNA *in vivo* through a non-canonical transphosphorylation mechanism, which allows it to regulate bacterial stress responses, persistence and virulence, making it an important drug target. Despite high quality structural data, however, the mechanistic details of MazF catalysis remain poorly understood. Our computational work demonstrates that *B. subtilis* MazF bypasses the need for the canonical RNase general acid/base residue by using the substrate as a proton acceptor in a substrate-assisted pathway. Catalysis is facilitated, in turn, by subtle interplay between active site preorganization and the dynamics of an extended water network connecting a distal RNA-binding residue to the scissile phosphate. This provides a new mechanism for RNA cleavage, broadening our understanding of non-canonical RNA catalysis.

## Introduction

Endoribonucleases are biologically essential enzymes that cleave RNA molecules internally, allowing cells to rapidly process, regulate, and degrade RNA (Houseley & Tollervey, 2009; Hui et al., 2014; Li et al., 2010). Among the natural sequence-specific endoribonucleases, the MazF family provides a particularly interesting example, combining highly selective RNA recognition with direct control of translation and cellular growth (Park et al., 2011; Zhang et al., 2005, 2003). In *Bacillus subtilis*, this family is represented by Endoribonuclease EndoA (*Bs*MazF), the toxic component of the chromosomal MazE-MazF type-II toxin-antitoxin system (Park et al., 2011). *Bs*MazF is a small 116-residue homodimeric endoribonuclease with the ability to inhibit cellular growth by cleaving single-stranded RNA, interfering with protein synthesis (Park et al., 2011; Pellegrini et al., 2005). Under normal conditions, MazF activity is suppressed through association with its cognate antitoxin EndoAI/MazE; the antitoxin occupies the RNA-binding region of the MazF dimer and prevents substrate recognition and cleavage (Simanshu et al., 2013). Structural studies (PDB ID: 4ME7 (Hoffer et al., 2017; Simanshu et al., 2013)) show that MazF proteins generally adopt the conserved MazF/CcdB-like fold, and that the RNA-binding cleft is formed at the interface between the two toxin monomers.

A distinctive feature *Bs*MazF is its sequence specificity (Zhang et al., 2003). Whereas *Escherichia coli* (*Ec*MazF) cleaves ACA sequences, *Bs*MazF recognizes 5′-UACAU-3′ and cleaves after the first U at U↓ACAU (↓indicates the cleavage site) (Park et al., 2011; Simanshu et al., 2013; Zhang et al., 2003). This specificity allows *Bs*MazF to act not simply as a nonspecific RNA-degradation enzyme but potentially as a regulator of selected subsets of transcripts (Park et al., 2011). Indeed, UACAU sites are enriched in several *B. subtilis* genes associated with secondary-metabolite biosynthesis, suggesting that *Bs*MazF activation could remodel the cellular transcriptome during changes in physiological state or environmental stress (Frenkel et al., 2026; Park et al., 2011). More broadly, toxin-antitoxin systems have been linked to regulation of bacterial growth and adaptation under stressful conditions, although the precise physiological role can vary substantially between individual toxin-antitoxin systems (Harms et al., 2018; Schuster & Bertram, 2013; Yamaguchi et al., 2011).

An available crystal structure of *Bs*MazF bound to an uncleavable RNA analogue (PDB ID: 4MDX (Simanshu et al., 2013)) places the scissile phosphate between R25 and T48 (**Figure 1**). The phosphate makes stabilizing contacts with the R25 side-chain on one side, and with the T48, Q50 and the A49 backbone amide groups on the other. Alanine substitution of either R25 or T48 abolishes MazF-associated toxicity, whereas the Q50A substitution does not, supporting specific catalytic roles for R25 and T48 (Simanshu et al., 2013). H59, located outside the immediate catalytic center, contributes to recognition of the terminal uracil of the UACAU motif (U7 in the crystallographic construct), and H59A likewise abolishes MazF-associated toxicity (Simanshu et al., 2013). Phylogenetic analysis indicates that R25, T48 and H59 are strongly conserved across bacterial MazF homologues (**Figure 1** and **Supplementary Figure 1**).

**Figure 1.**
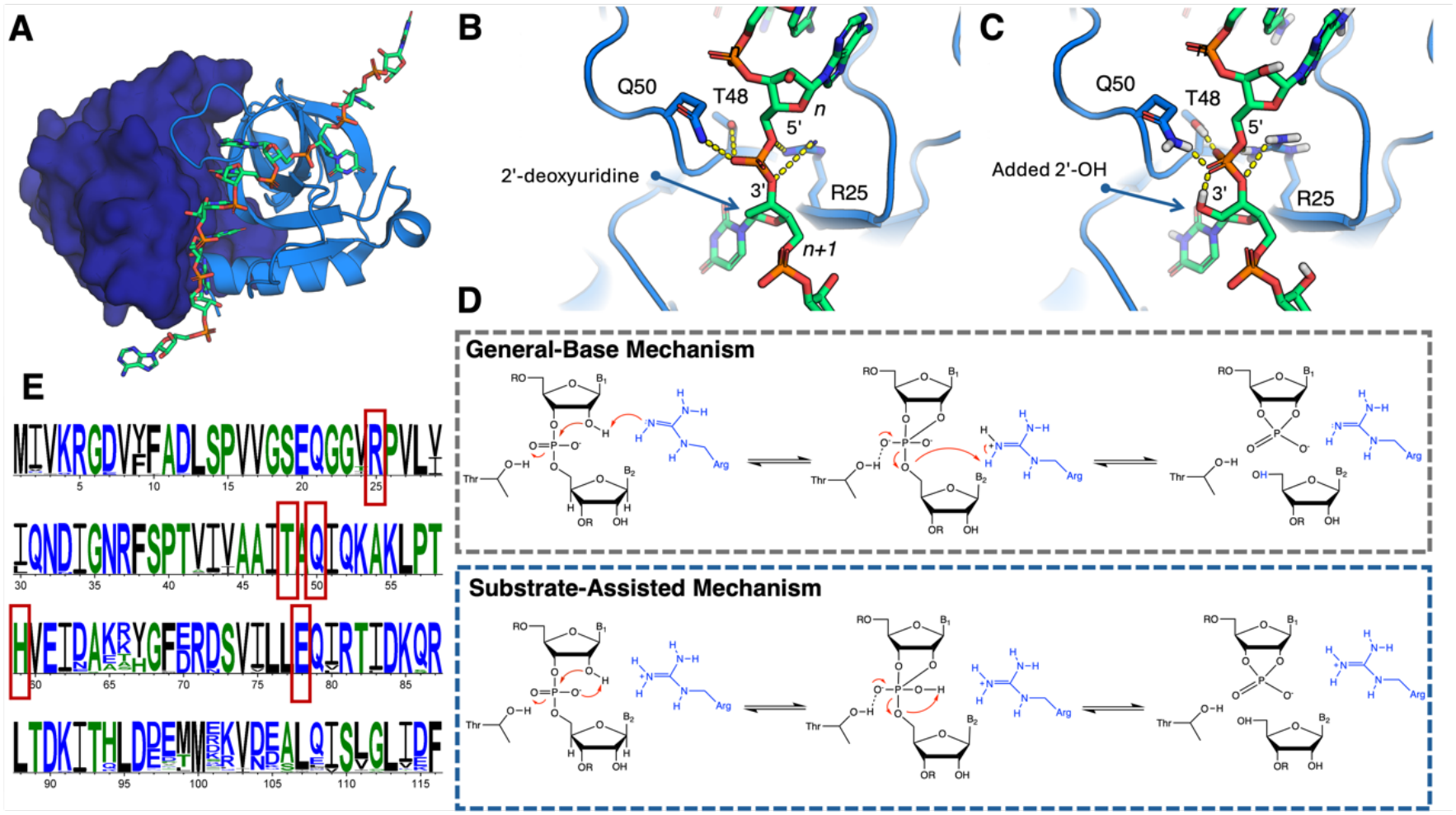
Structural organization, potential catalytic mechanisms, and conservation of key residues in *Bs*MazF. **(A)** Overview of the dimeric structure of *Bs*MazF in complex with RNA (PDB ID: 4MDX (Simanshu et al., 2013)). **(B)** The active site of *Bs*MazF, highlighting the R25, T48, and Q50 side-chains. Hydrogen bonds are shown as yellow dashed lines. **(C)** Structural model obtained after addition of the missing 2′-OH group and hydrogen atoms, followed by energy minimization (see **Materials and Methods**). **(D)** Comparison of two potential catalytic mechanisms: the previously proposed general-base mechanism, in which a catalytic arginine (Arg29) acts as a simultaneous acid and base and relays the proton to O5′ (Zorzini et al., 2016), as well as the substrate-assisted mechanism proposed here, involving proton transfer through the phosphate and formation of a pentacoordinate phosphorane intermediate. **(E)** WebLogo (Crooks et al., 2004) highlighting conserved positions R25, T48, Q50, H59 and E78 in red.

Despite the availability of these structural and functional data, the chemical mechanism of *Bs*MazF remains unresolved. MazF is thought to catalyze an RNase A-like transphosphorylation (Findlay et al., 1961; Thompson & Raines, 1994) in which the ribose 2′-OH attacks the adjacent phosphate, generating a 5′-OH and a cyclic phosphate product (Zhang et al., 2005; Zorzini et al., 2016). Unlike RNase A (Findlay et al., 1962, 1961; Panov et al., 1996), however, MazF lacks the canonical catalytic histidine pair, and thus the precise identity of the catalytic acid/base residue remains unresolved. The original *B. subtilis* structure suggested that R25 may mainly stabilize the transition state or product, while the general base activating the 2′-OH remained unidentified (Simanshu et al., 2013). A later study of *E. coli* MazF proposed that R29, equivalent to R25 in *Bs*MazF, acts as a proton relay, whereas T52, equivalent to T48, stabilizes negative charge at the scissile phosphate (Zorzini et al., 2016).

Such a mechanism would require the R25 guanidinium group to have a substantially perturbed p*K*_a_ in order to meaningfully populate its deprotonated form under physiological conditions, which is unlikely in the presence of the RNA substrate. To validate this, we estimated the p*K*_a_ of R25 in the RNA-bound BsMazF complex, explicitly retaining the RNA in the calculations. PROPKA 3.5 (Bas et al., 2008; Olsson et al., 2011)) predicted p*K*_a_ values of approximately 11.0 and 9.2 for the R25-equivalent residues in the two monomers, respectively, whereas DelPhiPKa (Wang et al., 2016, 2015) yielded substantially higher values of approximately 12.7 and 13.0. Despite the differences between the two estimations, both approaches indicate that R25 is expected to remain predominantly protonated around neutral pH. These calculations therefore do not support substantial population of the neutral arginine required for R25 to act as the initial general base responsible for direct abstraction of the ribose 2′-OH proton, and an alternative mechanistic explanation is needed. Previous studies of phosphate ester and phosphoanhydride hydrolysis have highlighted the mechanistic diversity of phosphoryl-transfer reactions and the importance of proton transfer and solvent organization (Duarte et al., 2015; García-Martínez et al., 2026; Kamerlin et al., 2013). Beyond the active site, the peripheral residue H59 is particularly interesting because it is essential for *Bs*MazF function, despite lying outside the immediate catalytic center (Simanshu et al., 2013). Specifically, its interaction with the terminal uracil, together with nearby residues such as E78, suggests a role in maintaining a catalytically competent RNA conformation (Simanshu et al., 2013). In this work, we have focused on T48 and H59 as probes of two potentially coupled aspects of MazF function: active-site chemistry and substrate preorganization. By comparing wild-type *Bs*MazF with the T48A and H59A variants (Simanshu et al., 2013), we aimed to determine how RNA recognition, proton transfer and transition-state stabilization are coordinated during phosphodiester-bond cleavage.

Our combined conventional molecular dynamics (MD), QM/MM and metadynamics (Laio & Parrinello, 2002) simulations reveal a mechanism that differs from the proton-relay model proposed for *E. coli* MazF (Zorzini et al., 2016). In our simulations, the ribose 2′-OH remains spatially separated from the guanidinium group of R25, making direct proton transfer between both groups unfavorable. Instead, deprotonation of the 2′-OH occurs through the RNA phosphate backbone, indicating a substrate-assisted proton-transfer mechanism in which a phosphate oxygen acts as the proton acceptor and promotes formation of the 2′-oxyanion nucleophile (see refs. (Acosta-Silva et al., 2017; Duarte et al., 2015; Katayanagi et al., 1993; Lee et al., 2026; Mones et al., 2007; Pei et al., 2015) for analogous mechanisms). Following nucleophile activation, T48 and R25 stabilize the developing negative charge in the phosphoryl-transfer region and the developing pentacoordinate phosphoryl-transfer transition state through hydrogen-bonding and electrostatic interactions (Nam et al., 2008; Rosta et al., 2011; Wong et al., 2011). Thus, rather than serving directly as the proton relay, T48 appears to play a key role in pre-organizing and stabilizing the reactive phosphate environment together with R25 (Warshel, 1978).

Following from this, our simulations reveal an additional role for H59 in coupling the distal RNA-recognition region to the catalytic center. In the wild-type enzyme, H59 is connected to E78 through an extended hydrogen-bonding network that also involves T48, thereby helping to organize the electrostatic and hydrogen-bonding environment of the non-bridging phosphate oxygens (OP1 and OP2) of the RNA backbone. Such pre-organization creates a hydrogen-bonding environment favorable for proton donation to the phosphate oxygen, OP1, and facilitates substrate-assisted deprotonation of the ribose 2′-OH, stabilizing the resulting phosphorane pentacoordinate intermediate. However, in the H59A variant, loss of the stabilizing interaction from H59 reorganizes the water-mediated hydrogen-bond network between E78, T48, and the RNA phosphate group, favoring T48 deprotonation and perturbing the geometry required for efficient 2′-oxyanion formation. This disruption provides a mechanistic explanation for the loss of toxicity observed for H59A (Simanshu et al., 2013), and suggests that H59 links RNA recognition to catalytic preorganization through a structured solvent network. Together, these results provide a detailed mechanistic framework for MazF-catalyzed RNA cleavage and reveal how substrate recognition and catalytic preorganization are coupled to proton transfer and transition-state stabilization in this family of endoribonucleases (Ekesan et al., 2022).

## Results

### Ground-State MD Simulations Establish the Importance of an Active Site Water Network

Following minimization and equilibration (see the **Materials and Methods**), the wild-type (WT) *Bs*MazF-RNA complex (PDB ID: 4MDX (Simanshu et al., 2013)) was subjected to three independent 500 ns conventional MD simulations. To characterize the geometry of the catalytic center, we monitored distances describing the interaction of the ribose 2′-OH with the nonbridging oxygens of the RNA phosphate backbone and with R25. Throughout the simulations, the 2′-OH nucleophile remained preferentially associated with a nonbridging phosphate oxygen, with the shortest 2′-OH/phosphate (OP1) distance averaging approximately 2.0 Å (**Figure 2**), whereas the alternative phosphate oxygen (OP2) remained at approximately 3.1 Å. In contrast, the corresponding distance between the 2′-OH proton and the guanidinium group of R25 remained substantially longer, averaging approximately 4.8 Å across the three replicas. Thus, the MD ensemble does not support conformational sampling of a geometry compatible with direct proton abstraction by R25. Instead, the persistent short contact between the 2′-OH and the RNA phosphate backbone is consistent with a substrate-assisted proton-transfer pathway, in which a nonbridging phosphate oxygen is geometrically positioned to accept the proton and generate the reactive 2′-oxyanion, as has been suggested for other related systems.(Acosta-Silva et al., 2017; Duarte et al., 2015; Kamerlin et al., 2013)

**Figure 2.**
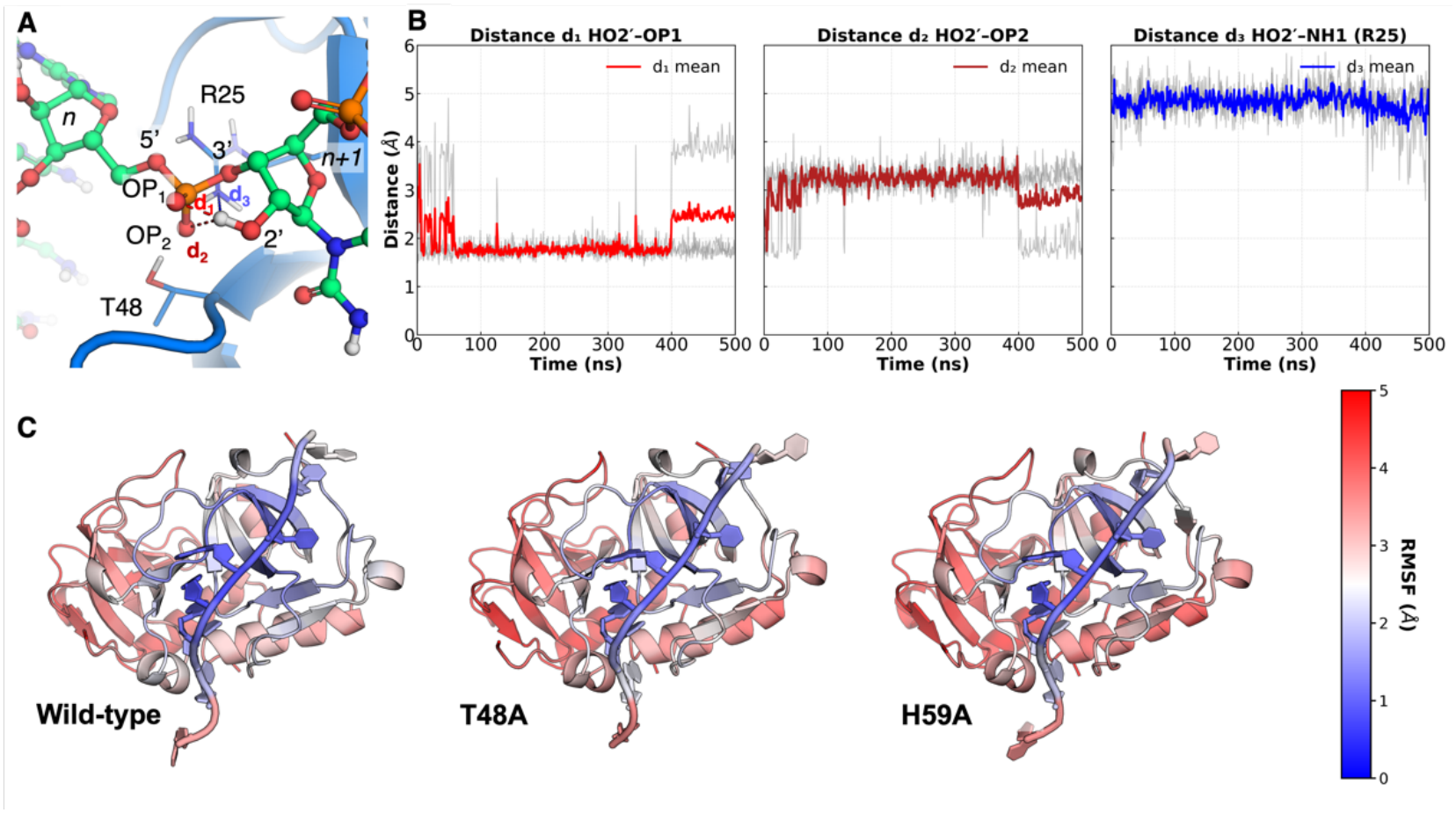
Structural and dynamical analysis of the MazF-RNA complex. **(A)** Definition of the catalytic distances d_1_, d_2_, and d_3_ around the scissile phosphate. These distances correspond to d_1_ = HO2′-OP1, d_2_ = HO2′-OP2, and d_3_ = HO2′-NH1(R25). **(B)** Time evolution of the catalytic distances over 3 x 500 ns MD simulations of the wild-type (WT) *Bs*MazF-RNA complex; individual replicas are shown in gray and the mean in color. **(C)** Root mean square fluctuations (RMSF, Å) of C_α_-atoms during our MD simulations mapped onto the WT, T48A, and H59A MazF-RNA structures, from low (blue) to high (red) flexibility.

This overall organization of the enzyme-RNA complex was not substantially disrupted by either the T48A or H59A substitutions (see **Supplementary Figure 2**). In the T48A simulations, the R25-associated distance remained long, with an average value of approximately 4.88 Å, while the shortest 2′-OH/phosphate contact remained within hydrogen-bonding distance. Similarly, in H59A, the R25 distance remained at approximately 4.92 Å, whereas a short 2′-OH/phosphate interaction was retained. These observations indicate that neither mutation converts the active site into a geometry favoring the previously proposed Arg-mediated proton relay; rather, the RNA phosphate backbone remains the most plausible proton acceptor in all three systems. The absence of major perturbations in substrate binding in the mutants was further supported by the binding-energy calculations and root mean square fluctuation (RMSF) analysis (**Figure 2** and **Supplementary Figure 3**). The distributions of calculated RNA-binding energies strongly overlap among WT, T48A, and H59A *Bs*MazF, with no evidence for a pronounced loss of RNA affinity in either mutant. Indeed, the mutant complexes retain RNA binding energies of similar magnitude to, or slightly more favorable than, the wild-type *Bs*MazF-RNA complex. Therefore, the experimentally observed loss of toxicity of the T48A and H59A variants cannot be readily attributed to destabilization or dissociation of the RNA substrate.

Consistent with this interpretation, the RMSF profiles of chains A and B of *Bs*MazF, and of the bound RNA, are highly similar among the three systems (see **Supplementary Figure 3**; note that the differences in the overall flexibility profiles between the two chains likely arise from the asymmetric binding of RNA, which is bound only to chain B). Specifically, the principal flexible regions of the protein are conserved across WT, T48A, and H59A *B*sMazF, and the RNA similarly maintains a comparable nucleotide-resolved fluctuation profile. In particular, neither mutation produces a generalized increase in RNA mobility that would indicate loss of substrate recognition or major disruption of the enzyme-RNA interface. The combined energetic and dynamical analyses therefore indicate that both mutants preserve the overall architecture and affinity of the MazF-RNA complex. Taken together, these results strongly suggest that the loss of function associated with T48A and H59A arises from disruption of catalysis rather than changes in RNA binding (see **Supplementary Figure 3)**.

Structurally, T48 lies directly adjacent to the scissile phosphate (**Figure 1**), and is therefore well positioned to modulate the electrostatic and hydrogen-bonding environment required for nucleophile activation and phosphoryl transfer. In addition, H59, although more distal from the reaction center, appears to contribute to the organization of the catalytic hydrogen-bonding network rather than simply to RNA recognition. Specifically, inspection of the wild-type trajectories revealed a persistent hydrogen-bonding pathway connecting T48 and H59 through an ordered network of interstitial water molecules. This solvent-mediated network provides a structural link between the distal H59 region and the catalytic phosphate environment. To quantify the stability of this solvent-mediated pathway, we analyzed the occupancy of four hydration sites (W1-W4) connecting H59 with T48 (**Figure 3**). In the wild-type complex, the individual hydration sites were highly populated, with mean occupancies of 66.4% (W1), 54.0% (W2), 86.7% (W3), and 90.3% (W4). The complete four-water arrangement was simultaneously present for 39.1% of the simulation time, indicating that the network is not a transient feature but a recurrent and well-organized element of the wild-type active-site architecture (**Figure 3E**). Thus, the two residues appear to affect different components of the same catalytic architecture: T48 acts locally at the scissile phosphate, whereas H59 contributes to maintaining the extended interaction network required to establish a proton-transfer-competent active site

**Figure 3.**
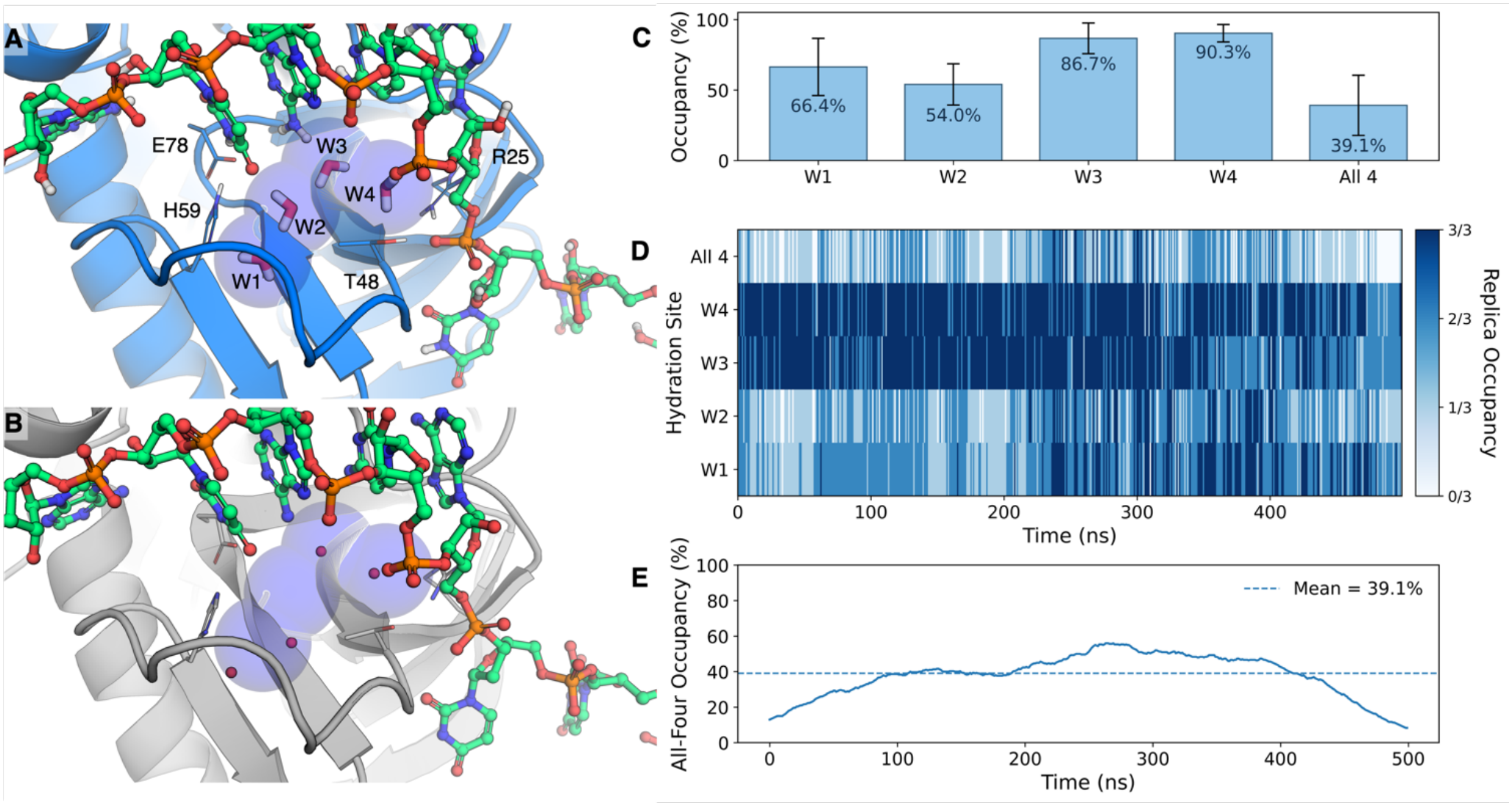
Organization and dynamics of the four-water network connecting H59 and T48 in wild-type *Bs*MazF. **(A)** *Bs*MazF active site, showing hydration sites W1-W4, defined using a 2.0 Å occupancy cutoff, with the corresponding hydration volumes shown as transparent spheres and relevant residues represented as sticks. **(B)** Superposition of the crystallographic waters from PDB ID: 4MDX (Simanshu et al., 2013) with the equilibrated hydration-site positions identified in the MD simulations. **(C)** Mean occupancy of hydration sites W1-W4 and of the complete four-water network across the three replicas; error bars represent the standard deviation between replicas. **(D)** Time-resolved hydration-site occupancy across the three 500 ns replicas, with the color scale indicating the number of replicas in which each site is occupied at a given time. **(E)** Rolling occupancy of the complete W1-W4 network along the trajectory, with the dashed line indicating the overall mean occupancy.

The organization of these water molecules was markedly disrupted in both mutants (**Supplementary Figure 4** and **5**). In the T48A variant, the occupancies of W1-W4 decreased to 33.3%, 54.7%, 67.5%, and 58.7%, respectively, and the probability of simultaneously populating all four hydration sites dropped to only 7.2% (**Supplementary Figure 4**). Similarly, in the H59A variant, the complete network occupancy was reduced to 11.5% (**Supplementary Figure 5**), despite the relatively high occupancies of W4 (89.1%) and W3 (65.7%). These data indicate that the presence of individual water molecules alone is insufficient to maintain the catalytic pathway; rather, the continuity and cooperative organization of the entire four-water chain are specifically stabilized in the wild-type environment. Further, in both mutants, replacement with alanine removes a polar side-chain interaction and disrupts the continuity of the water-mediated hydrogen-bond network.

In wild-type *Bs*MazF, the four water network connects the H59 side-chain with T48 and the catalytic phosphate environment, whereas removal of either the T48 hydroxyl group or the H59 side-chain breaks the continuity of the pathway (**Figure 3** and **Supplementary Figures 4** and **5**). Thus, H59 appears to be functionally connected to the catalytic center not through direct contact with the scissile phosphate, but through maintenance of a structured water network that links it to the T48 side-chain. Consistent with this interpretation, analysis of residue interaction networks (RIN) using Key Interaction Networks (KIN, (Yehorova et al., 2024)) revealed substantial reorganization of this RIN in both *Bs*MazF variants (**Figure 4**). Specifically, the T48A substitution produced widespread changes in the RIN extending beyond the immediate catalytic site, with particularly strong effects on interactions involving Q50, I51, H59, E78, and several more distal residues, consistent with a broader redistribution of the RIN following disruption of the T48-centered catalytic environment. In contrast, the H59A substitution produced more localized perturbation in the RIN, with H59 itself showing the largest change in interaction importance, together with V74, I51, E78, and E20. The corresponding structural network maps show both gained and lost interactions around these regions, supporting the view that T48 and H59 contribute to a connected interaction network necessary for catalytic pre-organization of the active site, rather than acting as isolated catalytic determinants by themselves (**Figure 4**).

**Figure 4.**
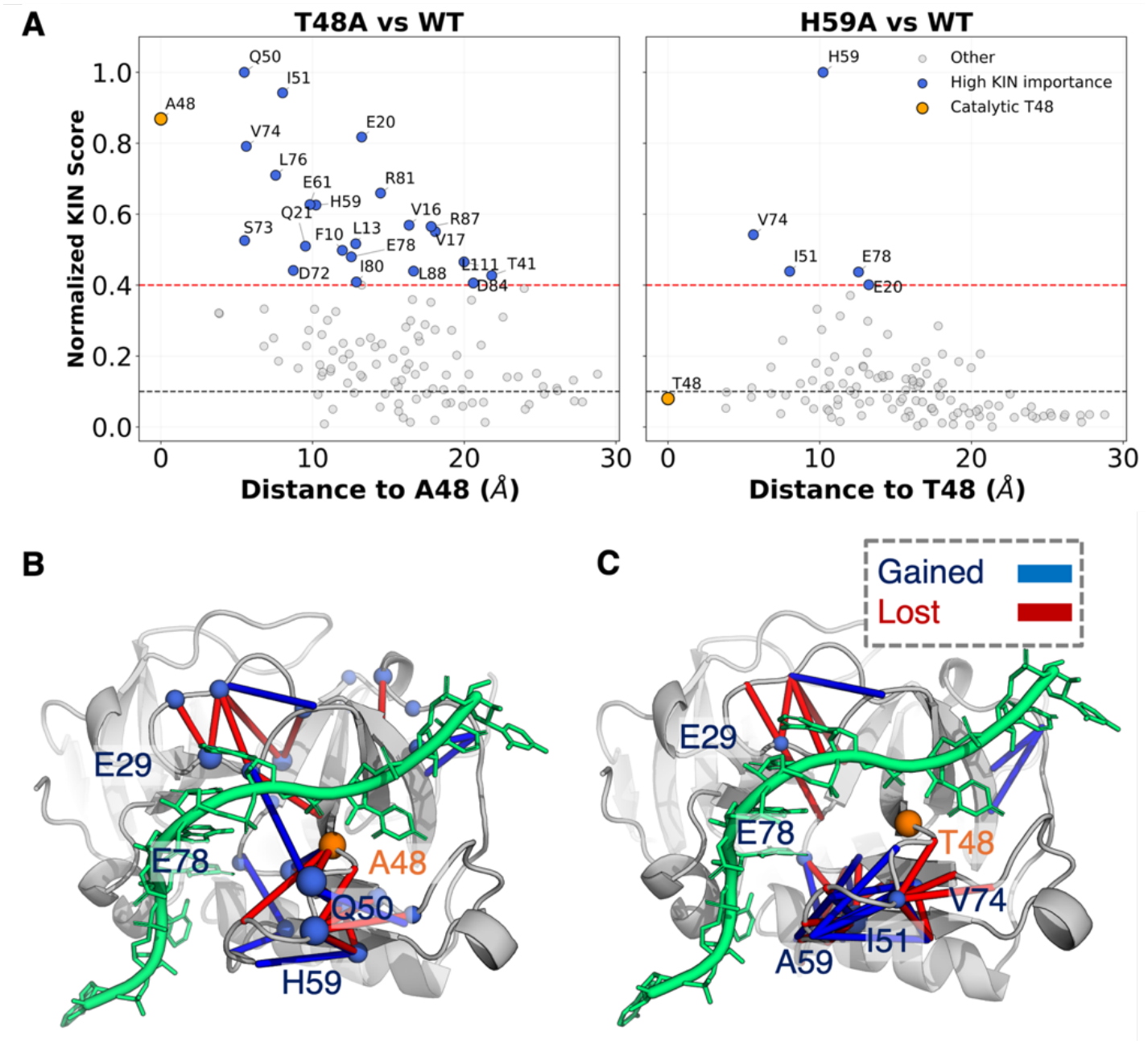
Key Interaction Networks (KIN, (Yehorova et al., 2024)) analysis reveals variant-dependent reorganization of the BsMazF interaction network. **(A)** Normalized KIN scores (Yehorova et al., 2024) plotted as a function of the Cα-atom distance of each residue from A48 in the T48A variant and T48 in the H59A variant, calculated relative to wild-type BsMazF. **(B, C)** Structural mapping of gained and lost interactions in **(B)** T48A and (C) H59A BsMazF.

Finally, to assess whether the T48A and H59A substitutions affect the conformational organization of the RNA substrate, we characterized the relative position and orientation of consecutive nucleobases, together with the sugar-puckering preferences of the scissile nucleotide in our simulations of the wild-type, T48A and H59A *Bs*MazF-RNA complexes (**Figure 5**). To this end, we monitored six geometrical parameters describing the relative translations (*D*_x_, *D*_y_, and *D*_z_) and rotations (*R*_x_, *R*_y_, and *R*_z_) between consecutive nucleobases during our simulations (**Figure 5A**). Additionally, simulations of the isolated RNA were performed to evaluate the extent to which binding to *Bs*MazF constrains the conformational dynamics of the RNA substrate.

**Figure 5.**
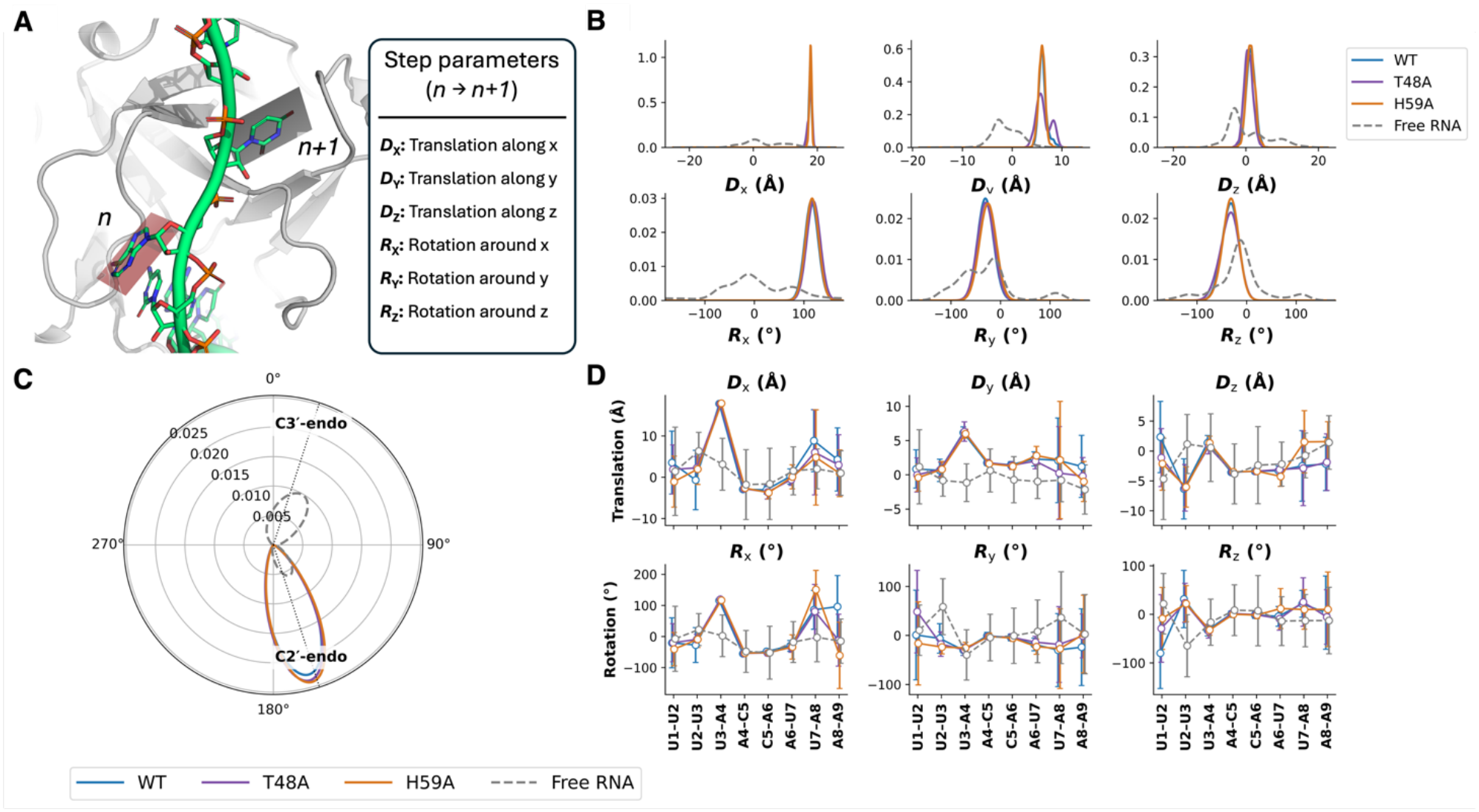
Conformational organization and dynamics of the RNA substrate in wild-type (WT), T48A, and H59A *Bs*MazF. **(A)** Representative structure of the RNA substrate bound to *Bs*MazF, illustrating the geometrical parameters used to characterize the relative position and orientation of consecutive nucleobases (*n* and *n+1*). The translational parameters *D*_x_, *D*_y_, and *D*_z_ (Å) describe the relative displacement along the *x*-, *y*-, and *z*-axes, respectively, whereas the rotational parameters *R*_x_, *R*_y_, and *R*_z_ (°) describe the relative rotation around the corresponding axes. The planes of the consecutive nucleobases at the cleavage site are highlighted. **(B)** Probability density distributions of the six geometrical parameters at the U3–A4 cleavage site. **(C)** Circular probability density distributions of the pseudo-rotation phase angle (P) of the scissile uridine (U3), with dotted lines indicating the characteristic C3′-endo (18°) and C2′-endo (162°) ribose conformations. In all panels, WT, T48A, H59A, and isolated RNA are represented in blue, purple, orange, and dashed gray, respectively. **(D)** Average values of the translational and rotational parameters along the RNA sequence in the 5′ to 3′ direction, with error bars representing the standard deviation across sampled MD frames (circular standard deviation for rotational parameters).

Interestingly, the WT, T48A, and H59A systems displayed highly similar distributions of the geometrical parameters at the U3-A4 cleavage site (**Figure 5B**). In particular, the pronounced displacement and rotation of the consecutive nucleobases at this position were preserved in both mutants, with average *D*_x_ and *R*_x_ values of approximately 18 Å and 117°, respectively. In contrast, the isolated RNA sampled a substantially broader range of conformations, highlighting the role of *Bs*MazF in restricting substrate flexibility. Comparable trends were observed along the RNA recognition sequence, although greater conformational variability was found toward the termini (**Figure 5D**).

Analysis of the sugar-puckering preferences of the scissile uridine further supported these observations (**Figure 5C**). In all three enzyme-bound systems, the ribose preferentially adopted a C2′-endo-like conformation, with an average pseudo-rotation phase angle of approximately 165° and a South population exceeding 99%. In contrast, the isolated RNA sampled both North and South conformations, with a predominant North population (69.6%). Thus, although binding to *Bs*MazF substantially restricts the conformational space of the RNA substrate, neither the T48A nor the H59A substitution appears to substantially perturb this conformational organization. This is also consistent with the overlapping RNA binding-energies shown **Supplementary Figure 3**.

Based on these data, we propose that H59 contributes to catalysis by organizing this water-mediated hydrogen-bonding network, which in turn modulates the orientation and proton-accepting properties of the phosphate oxygens. Consistent with this model, our data show that the H59A substitution disrupts the continuity and organization of this water channel without substantially affecting RNA binding (**Supplementary Figures 3** and **5**), providing a plausible molecular explanation for the experimentally observed loss of toxicity of the H59A variant. Thus, our simulations support a model in which substrate-assisted 2′-OH activation is mediated by the RNA phosphate backbone, while T48, R25, and a H59-dependent water network cooperate to pre-organize and stabilize the catalytic environment required for phosphodiester-bond cleavage.

### QM/MM-MD Simulations Reveal Michaelis Complex Reorganization in the H59A Variant

To further characterize the structural organization of the *Bs*MazF active site prior to the reaction sampling, we performed 10 ps QM/MM-MD simulations for the wild-type, T48A, and H59A systems. The initial geometry was taken from an equilibrated snapshot obtained from the preceding classical MD simulations. These equilibrated QM/MM ensembles were subsequently used as starting structures for the free-energy simulations of the catalytic reaction. We additionally monitored the distances d_1_ and d_2_, corresponding to the ribose 2′-OH interactions with OP1 and OP2, respectively, together with the nucleophilic 2′-O - P distance and the dihedral angle defined by 2′-OH-2′-O-OP1-P (**Figure 6** and **Supplementary Figures 6 and 7**).

**Figure 6.**
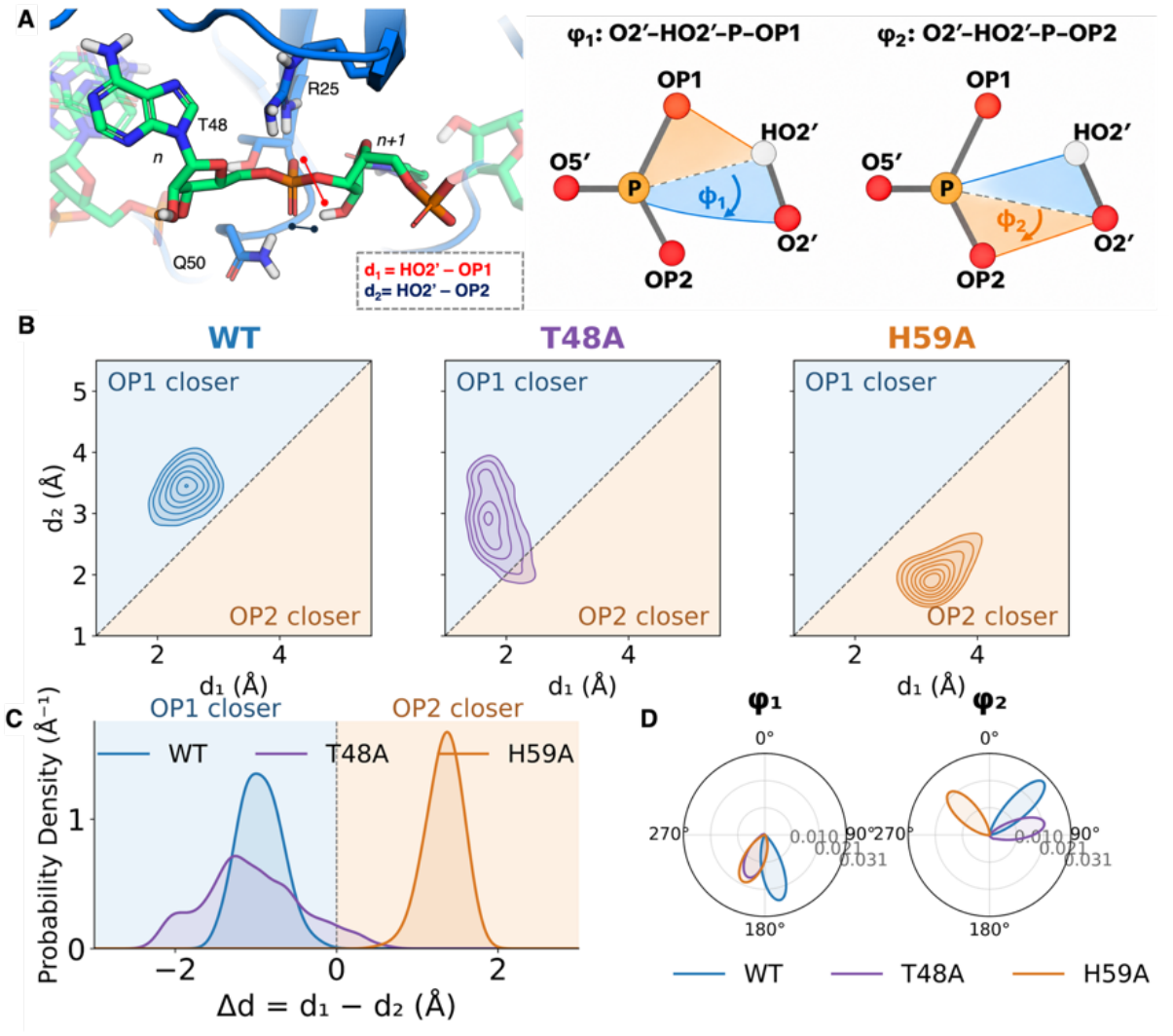
QM/MM-MD analysis of the orientation of the nucleophilic 2′-OH group relative to the scissile phosphate in wild-type (WT), T48A, and H59A *Bs*MazF. **(A)** Representative structure of the *Bs*MazF active site illustrating the distances d₁ (HO2′–OP1) and d₂ (HO2′–OP2), together with schematic representations of the two geometrical pseudo-dihedral angles, φ₁ (O2′–HO2′–P–OP1) and φ₂ (O2′–HO2′–P–OP2). **(B)** Two-dimensional probability density maps of d₁ and d₂, with the dashed diagonal separating conformations in which the hydroxyl proton is closer to OP1 (light blue) or OP2 (light orange). **(C)** Probability density distributions of the distance difference (Δd = d₁ − d₂), with negative and positive values indicating preferential proximity to OP1 and OP2, respectively. **(D)** Circular probability density distributions of φ₁ and φ₂, describing the relative orientation of the nucleophilic 2′-OH group with respect to the nonbridging phosphate oxygens. WT, T48A, and H59A are represented in blue, purple, and orange, respectively.

Compared with the relatively stable catalytic geometry observed for WT MazF, both T48A and H59A display increased conformational rearrangements within the QM/MM region. In the wild-type enzyme, the ribose 2′-OH preferentially interacts with OP1, with mean HO2′-OP1 and HO2′-OP2 distances of 2.47 ± 0.22 and 3.42 ± 0.23 Å, respectively (**Figure 6**). The T48A variant retains a preferential orientation of the ribose 2′-OH toward OP1, with mean HO2′-OP1 and HO2′-OP2 distances of 1.81 ± 0.23 and 2.86 ± 0.45 Å, respectively, indicating an even stronger OP1-oriented hydrogen-bonding geometry than in the wild-type enzyme. In contrast, H59A displays a clear reorientation of the 2′-OH toward OP2, with the corresponding distances shifting to 3.34 ± 0.28 Å for OP1 and 2.01 ± 0.25 Å for OP2. The distributions shown in **Figure 6** further emphasize these distinct conformational preferences. WT MazF remains exclusively OP1-oriented throughout the QM/MM-MD trajectory, with OP1 closer than OP2 in 100% of the sampled frames and an average distance difference, Δd = d_1_ − d_2_, of −0.94 ± 0.25 Å. T48A largely preserves this preference, with OP1 remaining closer in 93.8% of the trajectory and Δd = −1.04 ± 0.60 Å, although the broader distance and angular distributions indicate increased conformational heterogeneity. In contrast, H59A completely reverses the orientation of the 2′-OH, with OP2 closer in 100% of the sampled frames and Δd shifting by 1.33 ± 0.21 Å. This reorientation is also reflected in the pseudo-dihedral distributions: relative to WT, both mutants shift φ_1_, while H59A displays a particularly pronounced change in φ_2_, consistent with a distinct orientation of the nucleophilic 2′-OH relative to the nonbridging phosphate oxygens (**Figure 6**).

### QM/MM Metadynamics Simulations Establish a Substrate-Assisted Mechanism for RNA Cleavage by BsMazF and Variants

We next used QM/MM well-tempered metadynamics (QM/MM-WTMetaD) simulations (Barducci et al., 2008; Laio & Parrinello, 2002; Mahdizadeh et al., 2022) to model *Bs*MazF-catalyzed RNA cleavage, using as collective variables (CVs) that describe proton transfer and phosphoryl transfer (**Figure 7**), respectively. CV1 describes proton transfer from the nucleophilic ribose 2′-OH group toward the leaving-group O5′ atom and was defined as CV1 = *d*(*O*_nuc_–*H*) − *d*(*O*_lg_–*H*). CV2 describes phosphoryl transfer and was defined as CV2 = *d*(*P*–*O*_lg_) − d(*P*–*O*_nuc_), thereby monitoring formation of the *P*–*O*_nuc_ bond concomitantly with cleavage of the *P*–*O*_lg_ bond. The obtained free-energy surface for wild-type *Bs*MazF reveals a multistep addition-elimination RNA cleavage mechanism with associated proton transfer steps (**Figure 8**, **Supplementary Figure 8, and Supplementary Table 1**).

**Figure 7.**
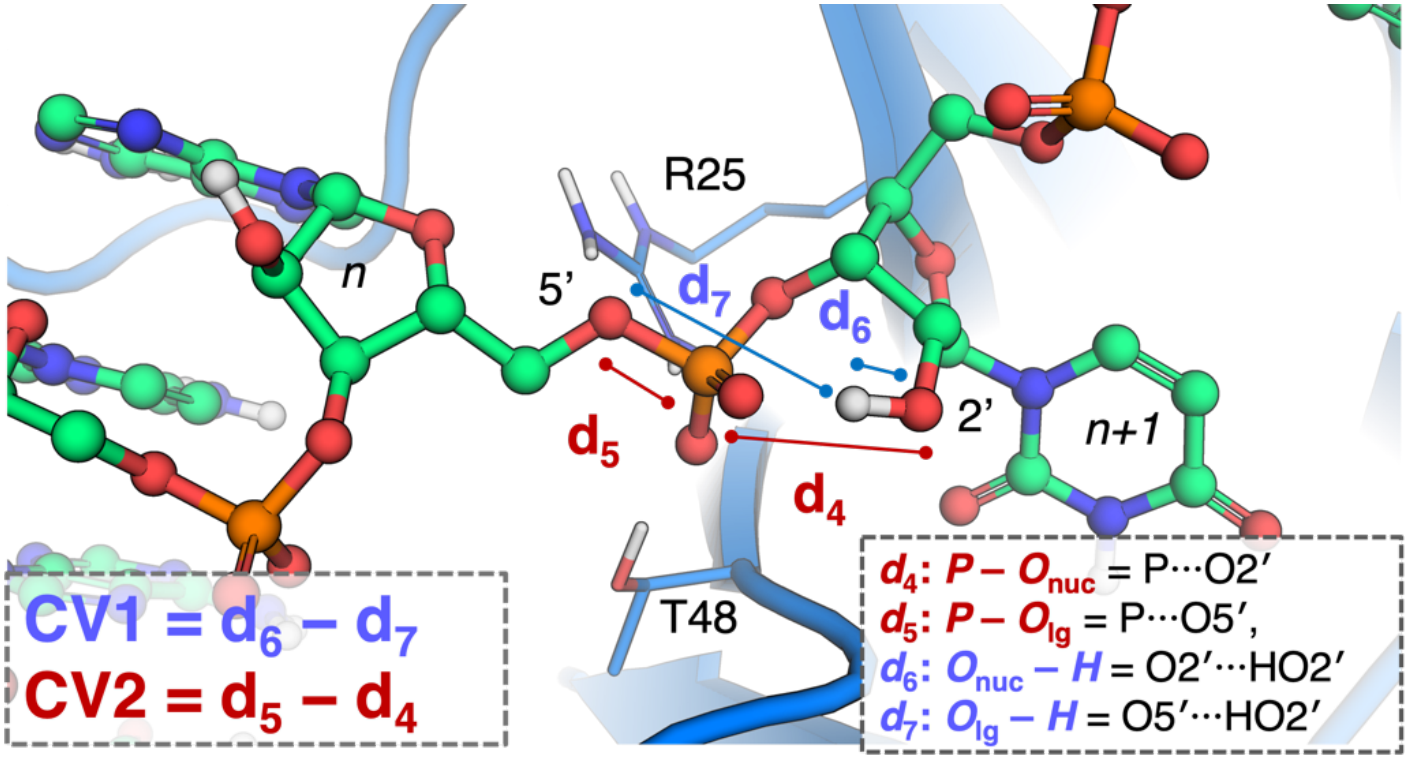
Collective variables used for the QM/MM well-tempered metadynamics simulations *(Barducci et al., 2008; Laio & Parrinello, 2002; Mahdizadeh et al., 2022)*. The nucleophilic oxygen *O*_nuc_ corresponds to the ribose O2′ atom, whereas *O*_lg_ corresponds to the O5′ leaving-group oxygen. The proton-transfer coordinate is defined as CV1 = *d*(*O*_nuc_–*H*) − *d*(*O*_lg_–*H*), and the phosphoryl-transfer coordinate as CV2 = *d*(*P*–*O*_lg_) − *d*(*P*–*O*_nuc_). The four component distances are explicitly indicated in the active-site representation.

**Figure 8.**
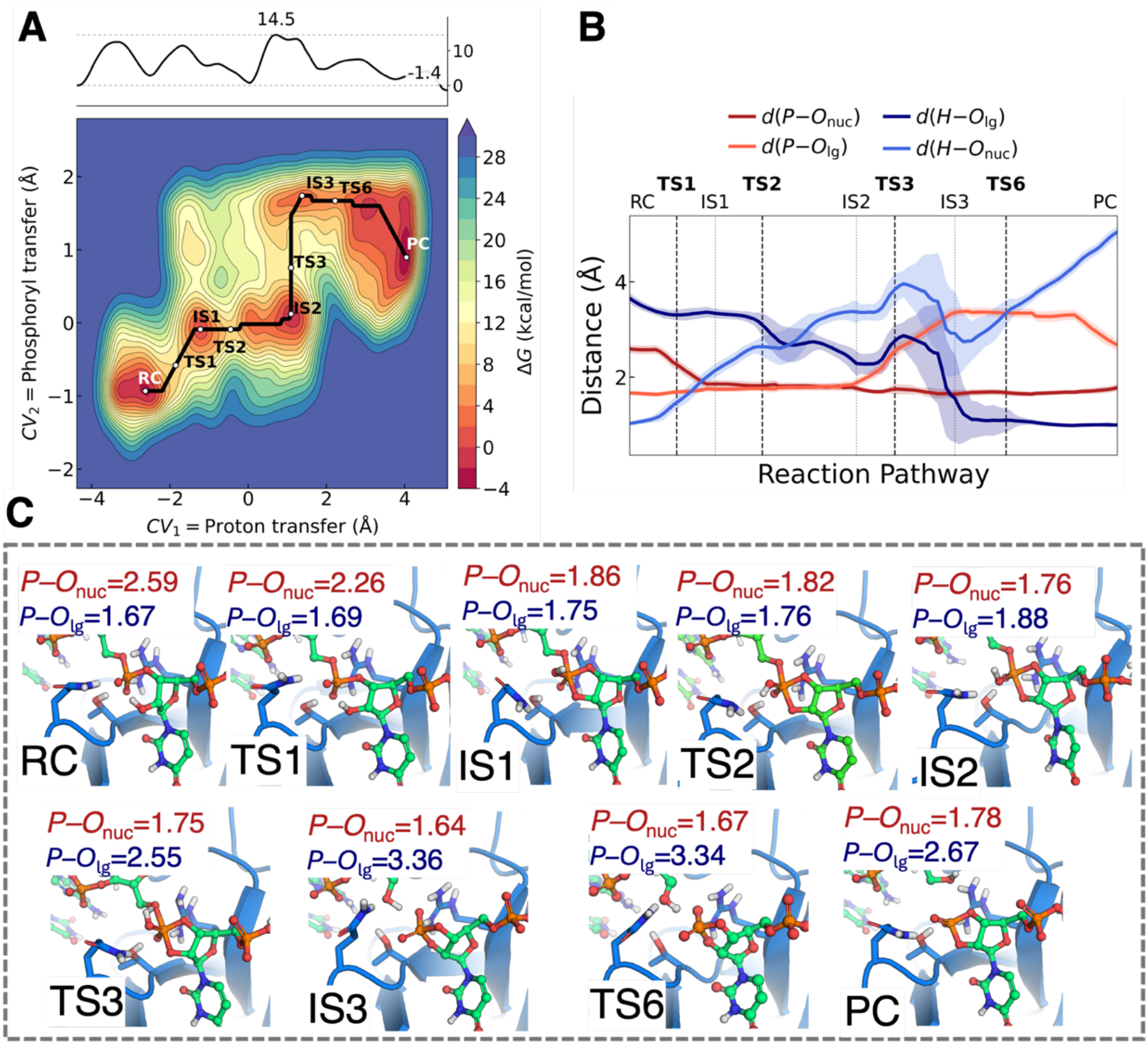
Free-energy landscape and structural evolution along the principal reaction pathway for the wild-type BsMazF-catalyzed RNA cleavage reaction. **(A)** Two-dimensional free-energy surface calculated using QM/MM well-tempered metadynamics simulations, showing the minimum free-energy pathway (MFEP) for the principal substrate-assisted reaction pathway connecting the reactant complex (RC), intermediates IS1–IS3, and product complex (PC), through the corresponding transition states TS1, TS2, TS3, and TS6. The one-dimensional free-energy profile along the MFEP is shown above the surface. **(B)** Evolution of the key reacting distances, *P-O*_nuc_, *P-O*_lg_, *H-O*_nuc_, and *H-O*_lg_, along the reaction pathway. Shaded regions represent the standard deviation of the sampled distances, and the corresponding average values are reported in **Supplementary Table 1. (C)** Representative structures of the stationary points along the principal pathway, shown sequentially as RC, TS1, IS1, TS2, IS2, TS3, IS3, TS6, and PC. The corresponding *P-O*_nuc_ and *P-O*_lg_ distances are indicated for each structure.

Our calculated free energy landscapes suggest the presence of two reaction paths, that start out similarly, diverge mid-pathway, and meet again at the final intermediate/product complex (**Figure 8, Supplementary Figure 8, and Supplementary Table 1**). The lower-energy pathway (Path 1) corresponds to the principal substrate-assisted mechanism, whereas Path 2 involves transient participation of R25 in leaving-group protonation. Both pathways start at the same reactant complex (RC), and undergo initial substrate-assisted deprotonation of the nucleophile oxygen (TS1/IS1). Along this step, *P*-*O*_nuc_ shortens from 2.59 to 2.26 to 1.86 Å (RC, TS1, IS1) with proton transfer to a non-bridging phosphate oxygen (OP1), while *P*-*O* elongates from 1.67 to 1.69 to 1.75 Å. Using an equilibrium *P-O* bond length of 1.61 Å, these geometries correspond to approximate *P*-*O*_nuc_/*P*-*O*_lg_ Pauling bond orders (Pauling, 1947) of 0.02/0.79, 0.08/0.74 and 0.38/0.58, corresponding to an early associative transition state leading to the phosphorane intermediate, with a free energy of 12.5 kcal mol^−1^ for TS1. This is followed by a second transition state (TS2) for rearrangement of the proton-transfer network (activation free energy of 11.4 kcal mol^-1^) as the proton migrates from OP1 towards the leaving-group oxygen, *O*_lg_, resulting in further tightening of the intermediate (*P*-*O*_nuc_/*P*-*O*_lg_ distances of 1.76/1.88 Å at IS2), followed by a rate-limiting transition state for *P*-*O*_lg_ cleavage (*P*-*O*_nuc_/*P*-*O*_lg_ distances of 1.75/2.55 Å at TS3, activation free energy of 14.5 kcal mol^-1^) leading to a product-like intermediate (IS3, *P*-*O*_nuc_/*P*-*O*_lg_ distances of 1.64/3.36 Å), which undergoes final low-barrier rearrangement to complete proton transfer to the leaving group (IS3 → TS6 → PC) to yield a more compact product state (PC, *P*-*O*_nuc_/*P*-*O*_lg_ distances of 1.78/2.67 Å), with an overall activation free energy of 14.5 kcal mol^-1^ corresponding to *P*-*O* cleavage from the phosphorane intermediate (TS3), and an overall reaction free energy of −1.4 kcal mol^−1^.

The free-energy surface for the wild-type enzyme also involves a second higher-energy pathway, leading to a transient R25-neutral state (Path 2, **Supplementary Figure 8** and **Supplementary Table 1**). This alternative pathway shares a common nucleophilic attack step (until IS1) with the preferred substrate-assisted pathway (Path 1). However, rather than undergoing internal rearrangement of the protonated phosphorane to facilitate proton transfer toward the leaving group (IS1 → TS2 → IS2 in Path 1), Path 2 proceeds through TS4 to a transient R25-neutral intermediate, accompanied by substantial elongation of the *P-O*_lg_ bond (IS1 → TS4 → R25-neutral). The pathway then crosses a second higher-energy transition state, TS5, located at 18.9 kcal mol⁻¹ relative to the RC, before reconnecting with Path 1 at the product-like intermediate IS3. Importantly, although TS4 is moderately energetically accessible from IS1 (activation free energy of 16 kcal mol^-1^), TS5 (proton transfer from the cyclic phosphate back to the arginine following *P-O*_lg_ cleavage) is much higher in energy (18.9 kcal mol^-1^) due to the spatial separation of the arginine and the cyclic phosphate following *P-O* distances (*P-O*_nuc_ = 1.69 Å and *P-O*_lg_ = 2.78 Å). This renders Path 2 kinetically unfavorable compared to a direct substrate-assisted mechanism.

Notably, both the T48A and H59A substitutions substantially reorganize the free-energy landscape relative to wild-type *Bs*MazF (**Figure 9**, **Supplementary Figure 9**, and **Supplementary Tables 2 and 3**). In the T48A variant, two distinct pathways are sampled, although their structural characteristics differ from those observed for the wild-type enzyme. Along the lowest-energy pathway, the first transition state, TS1, corresponding to nucleophilic attack coupled to substrate-assisted activation of the ribose 2′-OH, lies 11.8 kcal mol⁻¹ above RC, comparable to the corresponding transition state in the wild-type enzyme. Crossing TS1 leads to formation of the phosphorane intermediate IS1, located at 8.6 kcal mol⁻¹. The reaction then proceeds directly through TS2, at 16.2 kcal mol⁻¹ relative to RC, without the additional proton-network rearrangement observed along the principal wild-type pathway. TS2 is associated with progression toward the product (*P-O*_lg_ cleavage), and represents the highest-energy point along the lowest-energy/principal T48A pathway. The resulting intermediate, IS2, remains substantially destabilized, at 11.9 kcal mol⁻¹, compared with 0.7 kcal mol⁻¹ for the corresponding intermediate in the wild-type reaction. The system subsequently relaxes to the product complex (PC), with an overall reaction free energy of 1.1 kcal mol⁻¹. Thus, removal of the T48 hydroxyl group increases the energetic cost of the phosphoryl-transfer region, raising the maximum free-energy barrier from 14.5 kcal mol⁻¹ in wild-type *Bs*MazF to 16.2 kcal mol⁻¹ in T48A.

**Figure 9.**
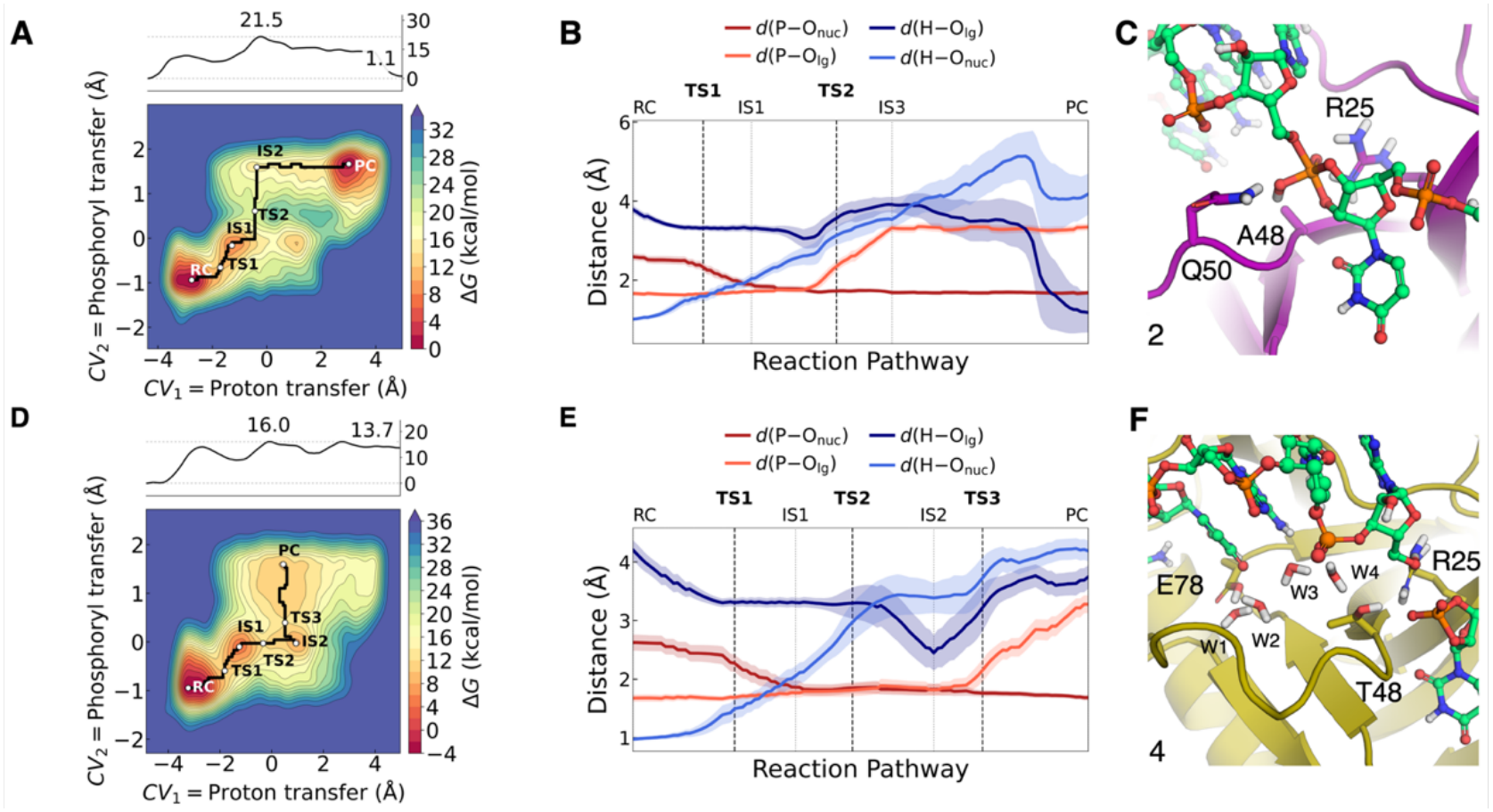
Free-energy landscapes and reaction-coordinate analysis of the T48A and H59A *Bs*MazF mutants. (**A**) Two-dimensional free-energy surface for the T48A BsMazF-catalyzed reaction, showing the principal minimum free-energy pathway (MFEP), representative intermediates, and transition states. (**B**) Evolution of the key reacting distances, *P-O*_nuc_, *P-O*_lg_, *H-O*_nuc_, and *H-O*_lg_, along the principal T48A reaction pathway. Shaded regions represent the standard deviation of the sampled distances; the corresponding average values are reported in **Supplementary Table 2**. (**C**) Representative structure of the T48A phosphorane intermediate, IS1, illustrating the organization of the scissile phosphate and the surrounding active-site residues R25, A48, and Q50. (**D**) Two-dimensional free-energy surface for the H59A BsMazF-catalyzed reaction, showing the corresponding MFEP, intermediates, and transition states. (**E**) Evolution of the key reacting distances, (*P-O*_nuc_), (*P-O*_lg_), (*H-O*_nuc_), and (*H-O*_lg_) along the H59A reaction pathway, with shaded regions representing the standard deviation of the sampled distances. **(F)** Representative structure of the H59A product complex (PC), highlighting the reorganized water-mediated interaction network involving E78, T48, R25, and hydration sites W1-W4.

A second, substantially higher-energy pathway is also sampled for T48A (**Supplementary Figure 9** and **Supplementary Table 2**). This pathway is initially identical to the principal (lowest-energy) route through IS1, but subsequently diverges through TS3 and IS3 before crossing TS4 and reaching the PC. Unlike the productive pathway, this branch primarily reflects reorganization of the proton-transfer steps and the phosphorane geometry before product formation. Reaching TS4 has an activation barrier of 25.1 kcal mol⁻¹ relative to the RC, making this alternative branch substantially energetically less favorable than the principal T48A pathway.

In the case of the H59A variant (**Figure 9**), and consistent with the preceding QM/MM-MD simulations, the ribose 2′-OH preferentially reorients toward OP2 rather than OP1, altering the proton-transfer geometry prior to phosphoryl transfer. The resulting free-energy surface displays a single dominant reaction pathway with the same overall addition–elimination chemistry observed for wild-type *Bs*MazF, but with proton transfer involving the alternative nonbridging phosphate oxygen, OP2, and no higher-energy branching pathway analogous to those identified for wild-type or T48A. Along this pathway, TS1, located 14.1 kcal mol⁻¹ above the RC, corresponds to nucleophilic attack of *O*_nuc_ on the phosphorus atom, coupled to initial transfer of the ribose 2′-OH proton to the phosphate. This leads to the phosphorane intermediate IS1, at 9.0 kcal mol⁻¹. The proton-transfer network then undergoes further reorganization through TS2, at 16.1 kcal mol⁻¹, orienting the proton associated with OP2 toward the leaving-group region and producing IS2, at 11.6 kcal mol⁻¹. Subsequent, *P-O*_lg_ cleavage proceeds through TS3, located at 16.0 kcal mol⁻¹, after which the system relaxes toward the product complex. Further, energetically, the phosphorane intermediates of the H59A variant are substantially destabilized compared with the wild-type *Bs*MazF catalyzed reaction, with IS1 increasing from 2.8 to 9.0 kcal mol⁻¹ and IS2 from 0.7 to 11.6 kcal mol⁻¹. The transition-state region is similarly shifted upward: TS1 increases from 12.5 to 14.1 kcal mol⁻¹, while TS2 and TS3 lie at approximately 16 kcal mol⁻¹ each. Thus, the maximum free-energy barrier for H59A is approximately 16.1 kcal mol⁻¹, compared with 14.5 kcal mol⁻¹ for the energetically preferred pathway in the wild-type enzyme. H59A therefore does not prevent access to phosphoryl-transfer chemistry, but rather reorganizes the proton-transfer pathway and reduces stabilization of both the pentacoordinate phosphorane intermediates and the associated transition-state region.

Finally, further structural analysis of species along the reaction pathway reveals a qualitatively different hydrogen-bonding and proton-transfer architecture in H59A (**Figure 9F**) compared with wild-type *Bs*MazF and the T48A variant. Specifically, and consistent with the preferential orientation of the ribose 2′-OH toward OP2 observed independently during the QM/MM-MD simulations (**Figure 6**), removal of H59 reorganizes the water-mediated interaction network involving T48 and E78. The H59A product complex shown in **Figure 9F** retains a reorganized network involving E78, T48, R25, and hydration sites W1–W4, illustrating how removal of the distal H59 side chain alters connectivity between the RNA-recognition region and the catalytic center. During progression toward *P-O*_lg_ cleavage, R25 also approaches the leaving-group region and contributes to stabilization of the developing negative charge. Overall, the H59A substitution therefore redirects catalysis through a distinct proton-transfer architecture involving OP2 and a reorganized network of T48, E78, R25, and active-site water molecules, while retaining access to phosphoryl-transfer chemistry.

## Discussion

The MazEF toxin-antitoxin (TA) system, which is comprised of a MazF toxin and a cognate MazE inhibitor antitoxin, is one of the best studied TA systems (Jepson et al., 2026). The MazF toxin, in turn, encodes a sequence-specific endoribonuclease, that cleaves single-stranded RNA (Zhang et al., 2003). When activated, MazF plays several important biological roles *in vivo*. For instance, in *E. coli*, MazF promotes the resolution of transcription-replication conflicts at ribosomal RNA genes, thus mitigating DNA damage and reducing cell mortality (Fleurier & Matic, 2025). Further, and importantly, the MazF toxin also plays a role in facilitating antibiotic resistance in *S. aureus* (Jain et al., 2022), and promoting *M. tuberculosis* drug tolerance and virulence in guinea pig models (Tiwari et al., 2015). Finally, MazF is an interesting model system for understanding the mechanisms of RNA cleavage *in vivo*, as it lacks the conserved histidine general acid/base motif observed in other RNases (Findlay et al., 1961, 1962), thus providing a mechanistic model for non-canonical transphosphorylation. However, despite the presence of high-quality structural information, the precise mechanistic details of MazF catalysis remain unresolved (Kamada et al., 2003; Simanshu et al., 2013).

Our simulations support a substrate-assisted mechanism for MazF catalysis, in which the RNA phosphate participates directly in proton transfer and an extended hydrogen-bonding network pre-organizes the active site (**Figures 3**, **6**, and **8** and **Supplementary Table 1**). Classical MD simulation shows that WT, T48A, and H59A retain broadly similar RNA-binding modes, flexibility, and binding energetics (**Figures 2** and **5**, **Supplementary Figures 2** to **5**), indicating that the experimentally observed loss of function of the mutants is not primarily caused by substrate destabilization. Instead, the main difference lies in the organization of the catalytic environment. In wild-type *Bs*MazF, H59 and T48 are connected through a recurrent chain of four conserved water molecules that links the RNA-recognition region with the scissile phosphate (**Figures 3**). The complete W1-W4 water network is present for 39.1% of the wild-type trajectory but drops to only 7.2% of simulation time in the T48A variant, and 8.7% of simulation time in the H59A variant, showing that catalytic competence depends on the continuity of the solvent-mediated hydrogen-bond network rather than simply on the presence of individual water molecules (**Figure 3** and **Supplementary Figures 4** and **5**).

The QM/MM calculations reveal how disruption of the catalytic hydrogen-bonding network translates into altered chemistry. In wild-type *Bs*MazF, the RNA phosphate participates directly in activation of the ribose 2′-OH, while T48 and R25 help stabilize the highly charged phosphoryl-transfer region (**Figures 6** and **8**, **Supplementary Figure 6**). The reaction proceeds through a sequence of pentacoordinate phosphorane intermediates, in which proton transfer is coupled to nucleophilic attack and subsequent *P-O*_lg_ bond cleavage. Removal of the T48 hydroxyl group substantially destabilizes this region. In T48A, IS1 and IS2 are shifted from 2.8 and 0.7 kcal mol⁻¹ in WT to 8.6 and 11.9 kcal mol⁻¹, respectively, while the principal cleavage transition state, TS2, increases to 16.2 kcal mol⁻¹ (**Figure 9A** to **C** and **Supplementary Table 2**). A separate higher-energy branch diverges after IS1 and proceeds through TS3 and IS3 before crossing TS4 toward product formation. This branch involves substantial reorganization of the phosphorane pentacoordinate phosphate and proton-transfer network together with progression toward *P-O*_lg_ cleavage, reaching a maximum free energy of 25.1 kcal mol⁻¹ at TS4. As in the wild-type enzyme, the substantially higher energetic cost of this alternate pathway renders this pathway kinetically unfavorable relative to the principal T48A pathway.

Finally, the H59A substitution perturbs the reaction through a distinct mechanism. Specifically, this substitution redirects the active site proton-transfer network, destabilizing key stationary points along the reaction pathway in the process. The ribose 2′-OH preferentially reorients toward OP2 instead of OP1, and the phosphorane intermediates are strongly destabilized, with IS1 and IS2 increasing to 9.0 and 11.6 kcal mol⁻¹, respectively (**Figures 6** and **9D** to **F** and **Supplementary Table 3**). The associated transition states are also shifted upward, with TS1, TS2, and TS3, located at 14.1, 16.1, and 16.0 kcal mol⁻¹, respectively. During this pathway, the reorganized water network supports proton transfer involving T48 and E78, while R25 approaches the leaving-group region and contributes to stabilization during *P-O*_lg_ cleavage. Thus, H59 directly influences the chemical step of catalysis despite its distance from the scissile phosphate, by helping maintain the solvent-mediated interaction network required to pre-organize the active site. The combined classical MD, interaction-network, and QM/MM analyses therefore show how a distal mutation can alter the chemical reaction pathway without substantially perturbing RNA binding.

Overall, our results support a model in which *Bs*MazF catalysis emerges from cooperation between the reactive RNA phosphate, T48, R25, H59, E78, and a structured solvent network. Water is therefore not simply a passive component of the active site, but part of the catalytic architecture that transmits hydrogen-bonding and proton-transfer connectivity between spatially separated regions of the enzyme. Disruption of this network, either locally through T48A or distally through H59A, reshapes the free-energy landscape and redirects proton transfer without preventing substrate binding. More broadly, these findings illustrate how enzymes lacking a canonical histidine acid/base pair can exploit substrate participation and organized solvent networks to achieve efficient phosphodiester cleavage, expanding the mechanistic repertoire available for RNA-cleaving enzymes.

## Materials and Methods

### System Preparation

As our starting point, we constructed a model of the MazF enzyme-substrate ground state (Michaelis complex), taking advantage of the crystal structure of *B. subtilis* MazF (*Bs*MazF) bound to an uncleavable RNA substrate analogue (PDB ID: 4MDX (Simanshu et al., 2013)). In the crystallographic complex, the reactive uridine is replaced by deoxyuridine (UUdUACAUAA), eliminating the 2′-OH nucleophile required for RNA cleavage while maintaining recognition of the UACAU consensus sequence. The missing 2′-OH group was therefore added to generate the native, cleavage-competent RNA substrate, while preserving the experimentally determined binding mode and active-site arrangement.

Starting from the prepared *Bs*MazF-RNA complex, the T48A and H59A variants were generated using tleap (Case et al., 2023). All crystallographic water molecules were retained in our simulations. The protein was described using the AMBER ff19SB force field (Tian et al., 2020), the RNA using OL3 parameters (Zgarbová et al., 2011), and water using the TIP3P water model (Mark & Nilsson, 2001). After an initial minimization *in vacuo* (Summa & Levitt, 2007), each system was solvated in a truncated octahedral box of TIP3P water using a 13 Å solvation buffer containing approximately 11,250 water molecules. Mg²⁺, Na^+^ and Cl⁻ ions, described using the Li and Merz ion parameters (Li et al., 2015; Li & Merz, 2014), were then added to the system to obtain a final salt concentration of 0.125 M and to neutralize the system.

### Conventional Molecular Dynamics Simulations

Following system preparation, the solvated complexes were minimized in three consecutive stages, first optimizing hydrogen atoms, followed by the solvent, and finally the entire system. The systems were subsequently heated from 100 to 300 K over 50 ps under an NVT ensemble using a Langevin thermostat (Loncharich et al., 1992), with a collision frequency of 1.0 ps⁻¹. During heating, harmonic positional restraints of 40 kcal mol⁻¹ Å⁻² were applied to the solute atoms and were subsequently reduced to 10 kcal mol⁻¹ Å⁻² over four consecutive NVT equilibration stages at 300 K. The systems were then equilibrated under NPT conditions at 300 K using a Berendsen barostat (Berendsen et al., 1984), after which all positional restraints were removed. For each system (wild-type, T48A, and H59A *Bs*MazF), three independent 500 ns production simulations were performed using the Amber 24 software (Case et al., 2024), yielding a total sampling time of 1.5 μs per system. The structural stability and convergence of the conventional MD simulations were assessed by monitoring the backbone RMSD over time and calculating block averages over five consecutive 100 ns windows (**Supplementary Figure 10A**). A 10 Å cutoff was applied to short-range nonbonded interactions, while long-range electrostatic interactions were treated using the particle-mesh Ewald (PME) method (Darden et al., 1993). Bonds involving water hydrogen atoms were constrained using the SHAKE algorithm (Ryckaert et al., 1977).

Trajectory analysis was performed using the cpptraj module of AmberTools (Case et al., 2023). MDAnalysis (Brownless et al., 2025) and WatCon (Brownless et al., 2025) were additionally used to characterize the organization and occupancy of conserved hydration sites and the continuity of the water-mediated hydrogen-bond network connecting H59 and T48. RNA conformational analysis was performed using CPPTRAJ (Case et al., 2023; Roe & Cheatham, 2013) by monitoring the relative translational (*D*_x_, *D*_y_, and *D*_z_) and rotational (*R*_x_, R_y_, and *R*_z_) parameters between consecutive nucleobases along the single-stranded RNA, together with the pseudo-rotation phase angle of the scissile uridine ribose to characterize its sugar-puckering preferences. Corresponding analyses were also performed for simulations of the isolated RNA to assess the conformational restriction imposed by binding to *Bs*MazF. Finally, RNA-binding energies were estimated using the MM-ISMSA method (Klett et al., 2012).

### Hybrid QM/MM Molecular Dynamics and Well-Tempered Metadynamics Simulations

Hybrid quantum mechanics/molecular mechanics QM/MM-MD simulations were initiated from the endpoints of the equilibrated classical MD trajectories. Structures were chosen to preserve a catalytically competent arrangement of the RNA substrate and the hydrogen-bonding network surrounding the scissile phosphate, including the W1-W4 hydration sites identified during the classical MD simulations. QM/MM simulations were performed using the Amber 24 (using SANDER) (Case et al., 2024), interfaced with ORCA 5.0 (Neese, 2022; Neese et al., 2020). The quantum-mechanical region comprised the side-chains of residues R25, T48, Q50, K53, H59, and E78, the four interstitial water molecules W1-W4, and the two RNA nucleotides spanning the scissile phosphodiester bond (see **Supplementary Figure 7)**. The corresponding mutations were introduced into the QM region for the T48A and H59A systems. The resulting QM regions contained 123 atoms for WT, 119 atoms for T48A, and 119 atoms for H59A (**Supplementary Figure 7**). The remaining protein, RNA, solvent, and ions were treated at the MM level using the same force-field parameters employed in the preceding classical MD simulations. The QM region was described using density functional theory with the PBE functional (Ernzerhof & Scuseria, 1999; Perdew et al., 1996) def2-SVPD basis and the auxiliary def2/J (Rappoport & Furche, 2010; Weigend & Ahlrichs, 2005) and D3 empirical dispersion correction. Electrostatic embedding was employed, such that the MM point charges polarized the QM electron density. Covalent bonds crossing the QM/MM boundary were treated using hydrogen link atoms, while QM/MM van der Waals interactions were described using the corresponding MM Lennard-Jones parameters. This treatment follows the QM/MM framework employed in our previous studies (Di Geronimo et al., 2025; van der Pol et al., 2025), where the QM density is explicitly polarized by the surrounding MM environment (Grimme et al., 2011, 2010). Prior to performing enhanced-sampling metadynamics simulations (Barducci et al., 2008; Laio & Parrinello, 2002; Mahdizadeh et al., 2022), each system was subjected to 10 ps of unbiased QM/MM-MD at 300 K, using a 1 fs time step, to allow relaxation of the active site at the QM/MM level. Local structural stability was assessed by monitoring the time evolution of the catalytic distances d₁ and d₂ and their block averages over five consecutive 2 ps windows (**Supplementary Figure 10B**). The resulting QM/MM structures were subsequently used as starting configurations for the QM/MM well-tempered metadynamics simulations (Barducci et al., 2008; Laio & Parrinello, 2002; Mahdizadeh et al., 2022) simulations. The RNA cleavage reaction mechanism was investigated using multiple-walker well-tempered metadynamics (Barducci et al., 2008; Raiteri et al., 2006), using PLUMED 2.8 (Bonomi et al., 2009; The PLUMED consortium, 2019; Tribello et al., 2014). For each system (wild-type, T48A, and H59A *Bs*MazF), 10 walkers were run in parallel and contributed collectively to the same bias potential. Two collective variables (CVs) were used to describe the reaction coordinate (**Figure 7**). CV1 described proton transfer from the nucleophilic ribose 2′-OH group toward the leaving-group O5′ atom and was defined as CV1 = d(*O*_nuc_–*H*) − d(*O*_lg_–*H*), where *O*_nuc_ corresponds to the ribose O2′ atom and *O*_lg_ to the O5′ leaving-group oxygen. CV2 described phosphoryl transfer and was defined as CV2 = d(P–O_lg_) − d(*P–O*_nuc_), thereby monitoring formation of the *P–O*_nuc_ bond concomitantly with cleavage of the *P–O*_lg_ bond. Together, these collective variables describe proton transfer, nucleophilic attack, and cleavage of the scissile phosphodiester bond.

Gaussian bias potentials with a width of 0.2 Å for both CVs were deposited every 75 MD steps. Well-tempered metadynamics simulations (Barducci et al., 2008; Laio & Parrinello, 2002; Mahdizadeh et al., 2022) were performed using a bias factor of 20 for wild-type and 25 for T48A and H59A *Bs*MazF. The larger bias factor used for the mutant systems was employed to facilitate sampling of the complete reaction pathway and promote transitions between the reactant and product regions, as these variants sampled the product region less readily. In total, 3200 Gaussian hills were deposited for about 220ps. The accumulated bias from all 10 walkers was combined to reconstruct the corresponding two-dimensional free-energy surfaces as a function of CV1 and CV2. Sampling convergence was assessed by monitoring the time evolution of both collective variables (CV1 and CV2), which showed repeated sampling of the relevant regions of the free-energy landscape for all three systems (**Supplementary Figure 11**). The resulting free-energy surfaces were subsequently analyzed using MEPSA (Marcos-Alcalde et al., 2015) to identify the minimum free-energy pathway (MFEP) connecting the reactant and product states. The representative reaction-coordinate distances and relative free energies obtained from QM/MM well-tempered metadynamics are summarized in **Supplementary Tables 1** to **3** for wild-type, T48A, and H59A *Bs*MazF, respectively. A Zenodo package with data necessary to be able to reproduce our simulations is provided at DOI: <u>10.5281/zenodo.24507006</u>.

## Author Contributions

Bruno Di Geronimo: Conceptualization; Methodology; Validation; Formal Analysis; Investigation; Data Curation; Writing - Original Draft; Writing - Review and Editing; Visualization; Project Administration. Shina Caroline Lynn Kamerlin: Methodology; Validation; Formal Analysis; Resources; Data Curation; Writing - Review and Editing; Supervision; Funding Acquisition.

## Supporting Information

Additional simulation analysis is provided as Supporting Information.

## AI Disclosure Statement

Gemini Hydrogen (Enterprise version) was used for fact checking, deep literature searches, and consistency checking of the manuscript. ChatGPT-6 Pro was used to assist with coding data-analysis workflows, and the preparation of plotting scripts. All AI use was performed with human oversight and validation, and the authors take responsibility for the contents of the manuscript.

## Acknowledgements

This work was supported by the National Institute of General Medical Sciences (NIGMS) of the National Institutes of Health under award number 1R35GM161177. S.C.L.K. is the Georgia Research Alliance - Vasser Woolley Chair of Molecular Design at the Georgia Institute of Technology. Simulations prior to award 1R35GM161177 were performed using resources provided by the National Academic Infrastructure for Supercomputing in Sweden (NAISS) through awards NAISS 2025/8-11 and NAISS 2026/1-213. This work used the Hive cluster, which is supported by the National Science Foundation under grant number 1828187. This research was supported in part through research cyberinfrastructure resources and services provided by the Partnership for an Advanced Computing Environment (PACE), including use of the Phoenix high-performance computing cluster.

## Conflict of Interests Statement

S.C.L.K. is a scientific advisor for Dayhoff Labs, a technology company that builds foundational AI models to solve problems at the chemistry / biology interface.

## Data Availability Statement

A simulation data package coupled with any non-standard scripts necessary to reproduce the results reported in this study are available at Zenodo under DOI: 10.5281/zenodo.24507006

## Notes

https://zenodo.org/records/24507006

