## Supplementary Information for "An Extended Hydrogen-Bond Network Underpins MazF Endoribonuclease Activity"

Corresponding author email address: skamerlin3@gatech.edu

### Table of Contents


***Supplementary Figures*** ... ***S3***

- Supplementary Figure 1. ... S3
- Supplementary Figure 2. ... S4
- Supplementary Figure 3. ... S5
- Supplementary Figure 4. ... S6
- Supplementary Figure 5. ... S7
- Supplementary Figure 6. ... S8
- Supplementary Figure 7. ... S9
- Supplementary Figure 8. ... S10
- Supplementary Figure 9. ... S12
- Supplementary Figure 10 ... S13
- Supplementary Figure 11. ... S14

***Supplementary Tables*** ... ***S15***

- Supplementary Table 1. ... S15
- Supplementary Table 2. ... S16
- Supplementary Table 3. ... S17

***Supplementary References*** ... ***S18***

### Supplementary Figures

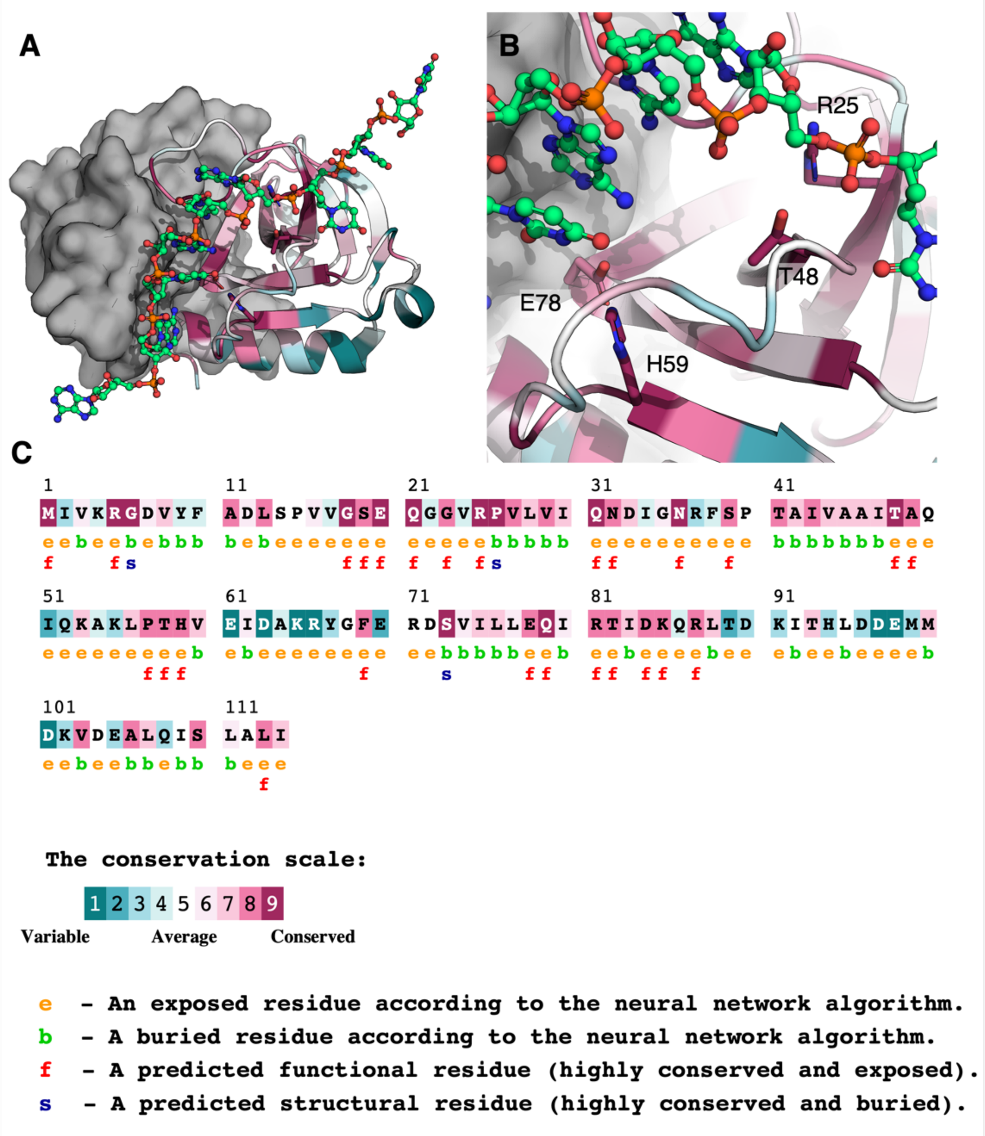



**Supplementary Figure 1. Evolutionary conservation analysis of the *Bacillus subtilis* MazF (*Bs*MazF) sequence. (A)** ConSurf (Ashkenazy et al., 2010; Glaser et al., 2003) conservation analysis and scores mapped onto the overall MazF structure. **(B)** Close-up of the active-site region highlighting key residues R25, T48, H59, and E78 according to their evolutionary conservation. **(C)** Sequence-based ConSurf (Ashkenazy et al., 2010; Glaser et al., 2003) conservation profile across the full MazF sequence. The corresponding conservation scale (where 1 corresponds to the most variable and 9 corresponds to the most conserved residues) is also highlighted on the figure.

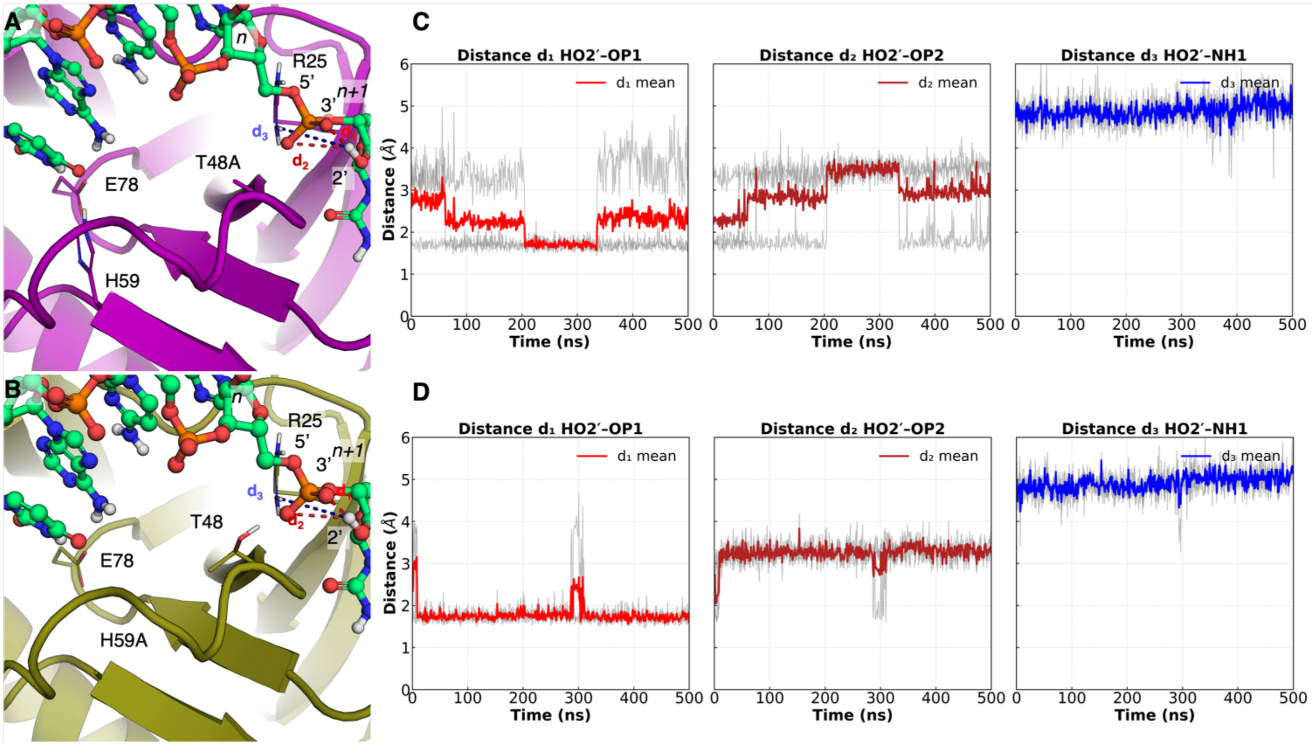


**Supplementary Figure 2. Active-site organization and catalytic-distance analysis of the T48A and H59A *Bs*MazF variants. (A**, **B)** Close-up view of the T48A and H59A variants active site respectively, highlighting the relevant catalytic residues and the monitored distances $d_1$, $d_2$, and $d_3$. These distances correspond to the distance between the ribose 2′-OH proton and the OP1 nonbridging phosphate oxygen ($d_1$), the distance between the ribose 2′-OH proton and the OP2 nonbridging phosphate oxygen ($d_2$), and the distance between the ribose 2′-OH proton and the NH1 atom of R25 (d3). **(C, D)** Time evolution of distances $d_1$, $d_2$, and $d_3$ during MD simulations of the T48A and H59A variants respectively.

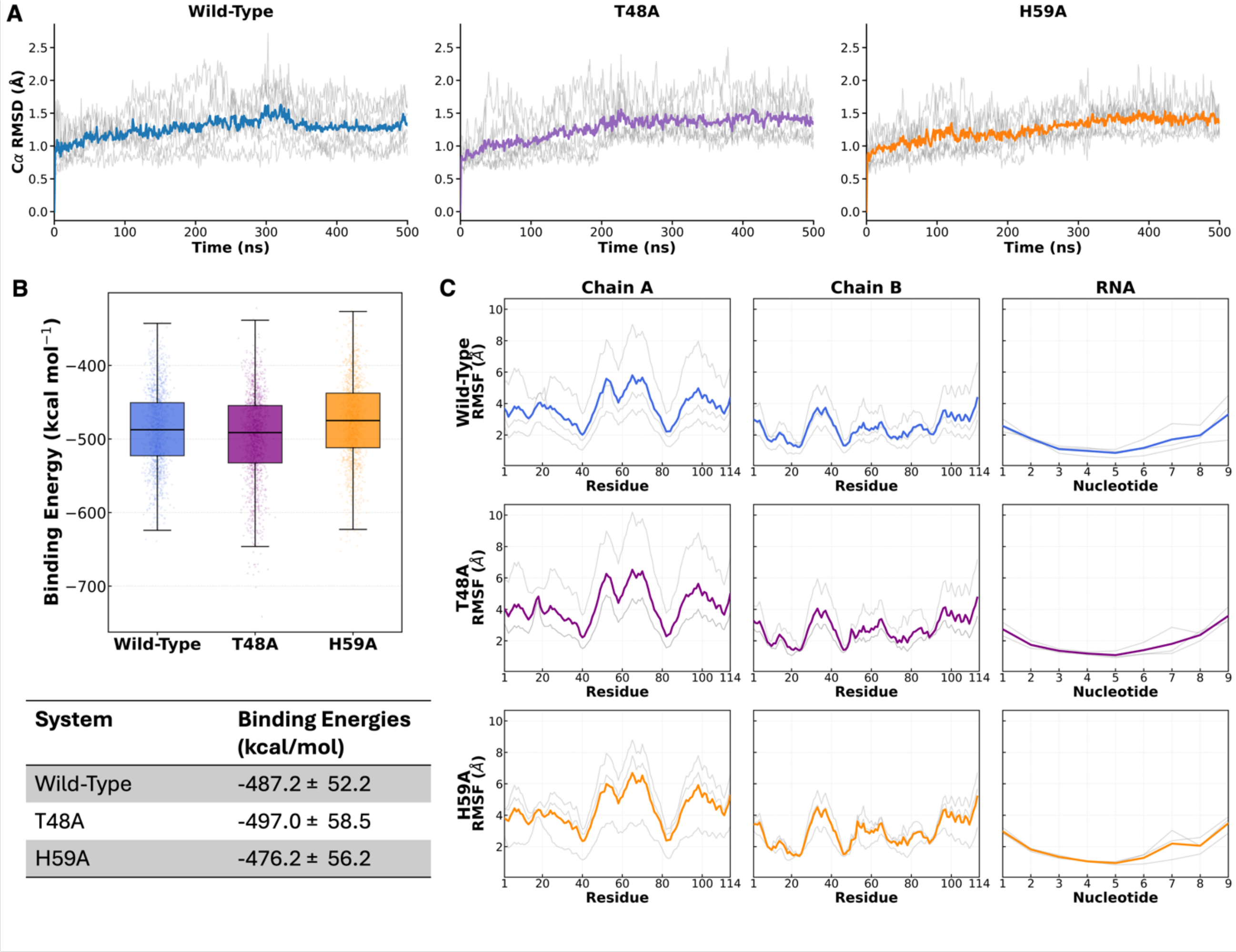


| System | Binding Energies (kcal/mol) |
| --- | --- |
| Wild-Type | -487.2 ± 52.2 |
| T48A | -497.0 ± 58.5 |
| H59A | -476.2 ± 56.2 |

**Supplementary Figure 3. RNA-binding energetics and conformational flexibility in wild-type (WT), T48A, and H59A *Bs*MazF-RNA complexes.** (**A**) $C_\alpha$-atom root mean square deviation (RMSD, Å) values over the 500 ns MD simulations for WT, T48A, and H59A *Bs*MazF. Individual chain A and B trajectories from each replica are shown in gray, while the colored line represents the mean across all chains and replicas. (**B**) MM-ISMSA binding-energy (Klett et al., 2012) distributions for the WT, T48A, and H59A *Bs*MazF-RNA complexes. The central line indicates the median, the box represents the interquartile range, and the whiskers show the spread of the data. Individual energy values are shown as points. (**C**) Root mean square fluctuation (RMSF, Å) profiles from 3 x 500 ns MD simulations of *Bs*MazF chains A and B with bound RNA. The colored lines represent the mean RMSF values, while individual replicates are shown in gray.

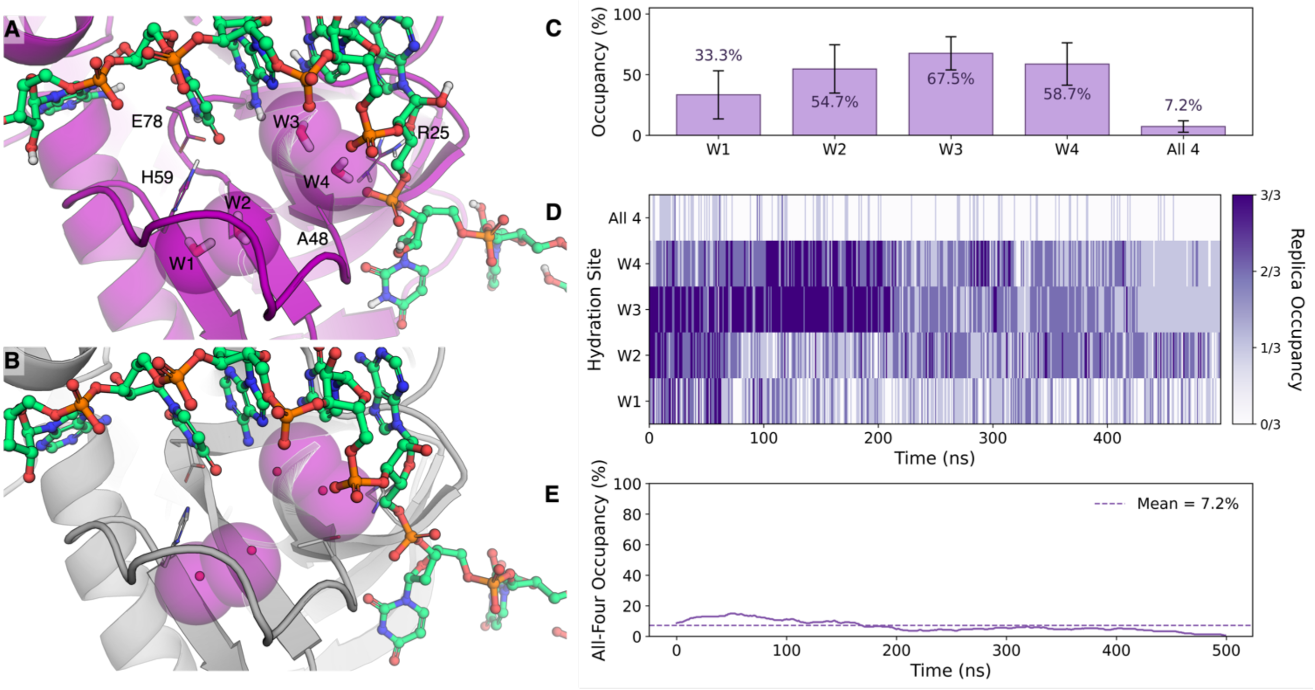


**Supplementary Figure 4. Organization and dynamics of the four-water network connecting positions H59 and A48 in the T48A *Bs*MazF variant.** (**A**) T48A *Bs*MazF active site, showing hydration sites W1-W4, defined using a 2.0 Å occupancy cutoff, with the corresponding hydration volumes shown as transparent spheres and relevant residues represented as sticks. (**B**) Superposition of the crystallographic waters from PDB ID: 4MDX (Simanshu et al., 2013) with the equilibrated hydration-site positions identified in the MD simulations. (**C**) Mean occupancy of hydration sites W1-W4, and of the complete four-water network across the three replicas. Error bars represent the standard deviation between replicas. (**D**) Time-resolved hydration-site occupancy across the three 500 ns replicas, with the color scale indicating the number of replicas in which each site is occupied at a given time. (**E**) Rolling occupancy of the complete W1-W4 network along the trajectory, with the dashed line indicating the overall mean occupancy.

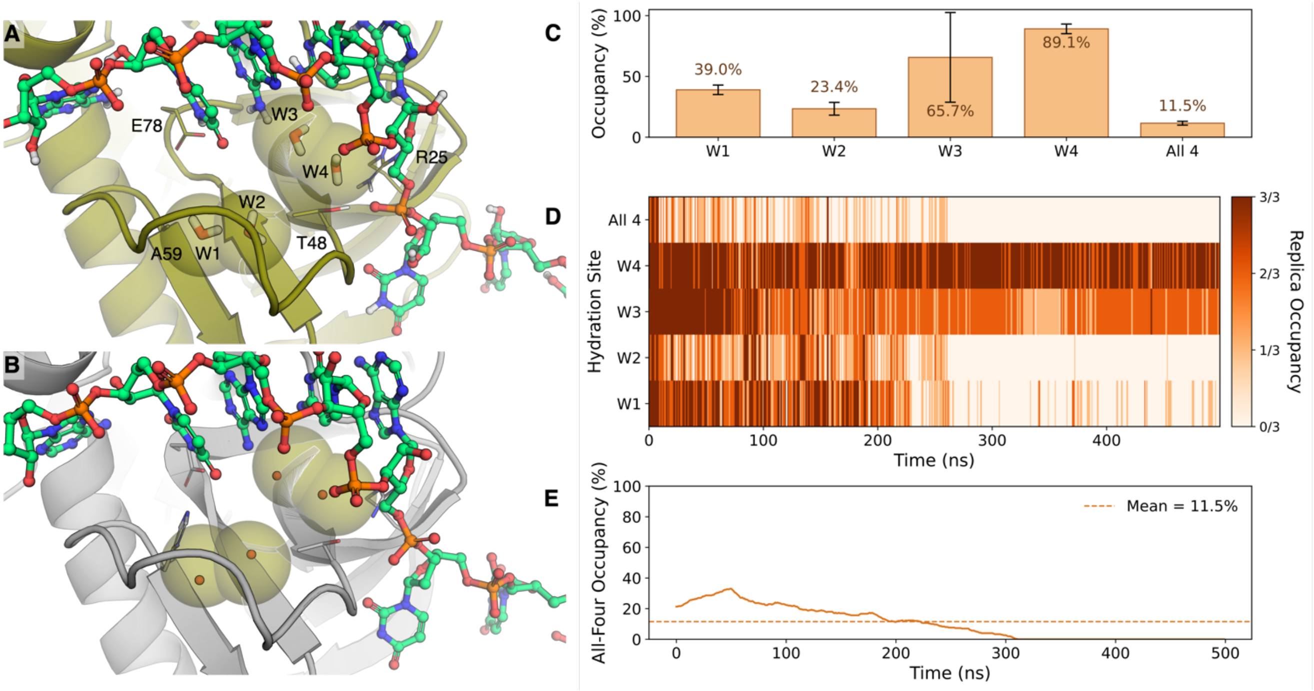


**Supplementary Figure 5. Organization and dynamics of the four-water network connecting positions A59 and T48 in the H59A *Bs*MazF mutant.** (**A**) H59A *Bs*MazF active site, showing hydration sites W1-W4, defined using a 2.0 Å occupancy cutoff, with the corresponding hydration volumes shown as transparent spheres and relevant residues represented as sticks. (**B**) Superposition of the crystallographic waters from PDB ID: 4MDX (Simanshu et al., 2013), with the equilibrated hydration-site positions identified in the MD simulations. (**C**) Mean occupancy of hydration sites W1-W4 and of the complete four-water network across the three replicas. Error bars represent the standard deviation between replicas. (**D**) Time-resolved hydration-site occupancy across the three 500 ns replicas, with the color scale indicating the number of replicas in which each site is occupied at a given time. (**E**) Rolling occupancy of the complete W1-W4 network along the trajectory, with the dashed line indicating the overall mean occupancy.

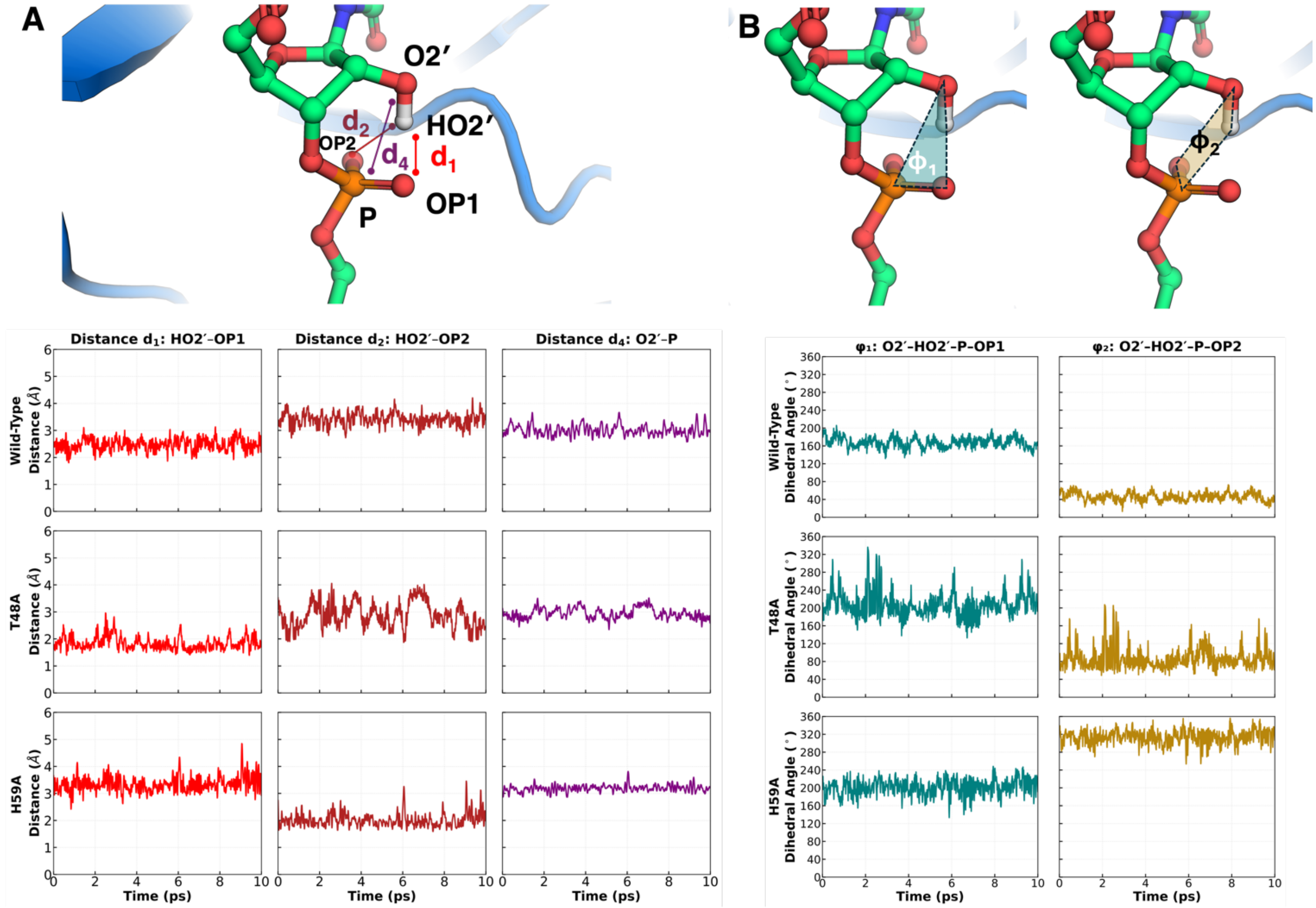


**Supplementary Figure 6. Structural evolution of key catalytic distances during QM/MM-MD simulations.** (**A**) Time evolution of the monitored catalytic distances for wild-type, T48A, and H59A *Bs*MazF during the 10 ps QM/MM-MD simulations, including the HO2′–OP1 ($d_1$), HO2′–OP2 ($d_2$), and O2′–P ($d_4$) distances. (**B**) Time evolution of the corresponding pseudo-dihedral angles $\varphi_1$ (O2′–HO2′–P–OP1) and $\varphi_2$ (O2′–HO2′–P–OP2). Note that these trajectories were only used to generate snapshots for subsequent QM/MM well-tempered metadynamics simulations (Barducci et al., 2008; Laio & Parrinello, 2002; Mahdizadeh et al., 2022).

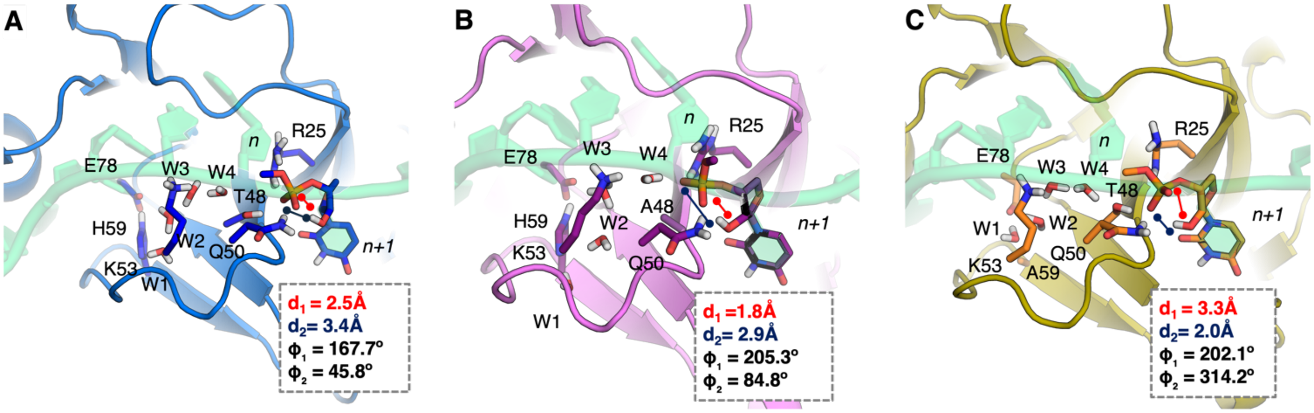


**Supplementary Figure 7. QM region and geometrical characterization of the QM/MM-MD simulations.** (**A-C**) QM regions used for the wild-type, T48A, and H59A *Bs*MazF systems, respectively. The selected QM region includes residues directly involved in catalysis and in the extended hydrogen-bonding network (R25, T48/A48, Q50, K53, H59/A59, and E78), the four interstitial water molecules W1–W4, and the RNA nucleotides surrounding the scissile phosphodiester bond. The corresponding average catalytic distances and geometrical angles sampled during the 10 ps QM/MM-MD trajectories are reported for each system, providing a quantitative description of the orientation of the ribose 2′-OH and its relationship to the nonbridging phosphate oxygens and the reacting phosphorus center (see **Figure 7** for reference).

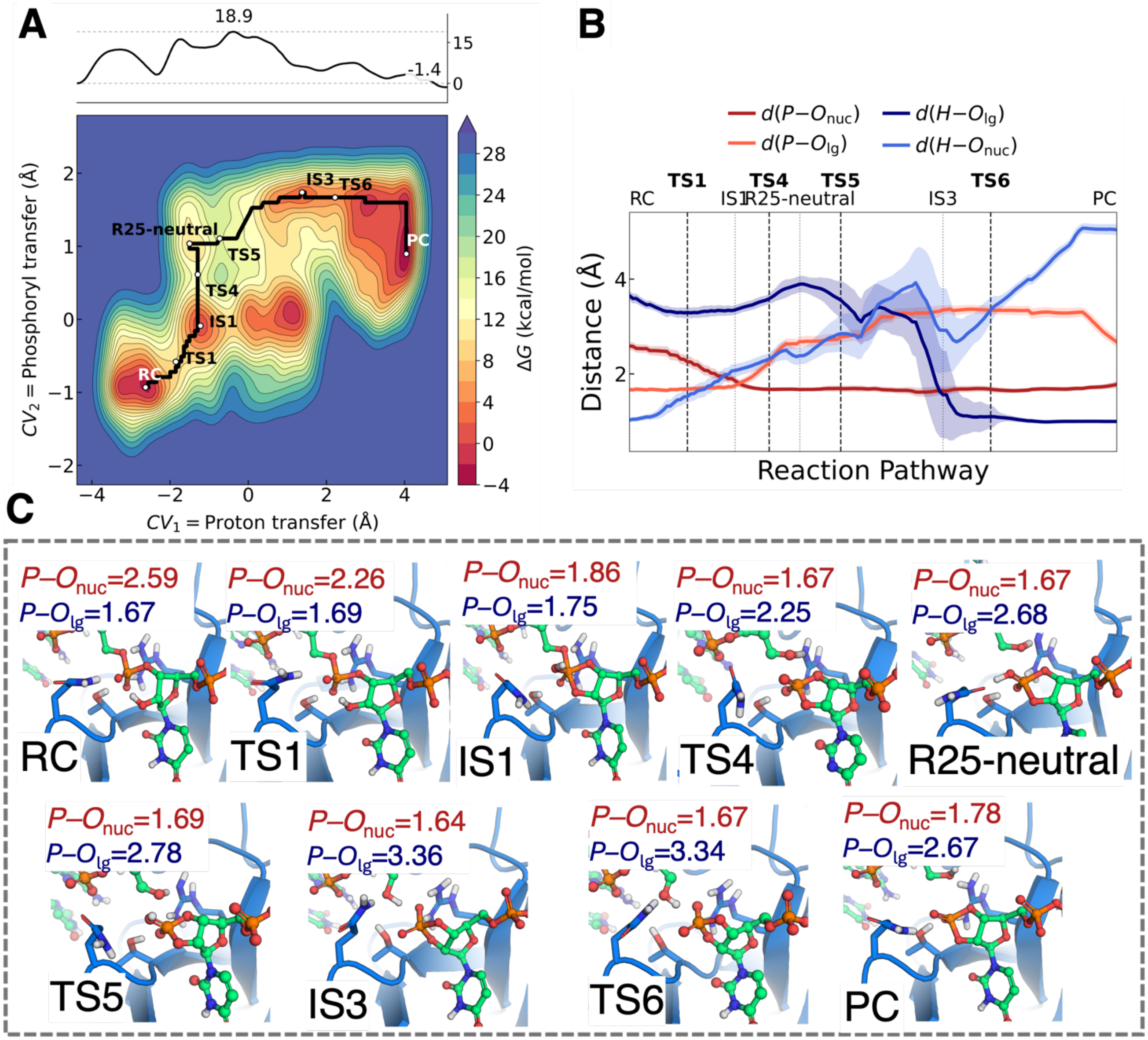


**Supplementary Figure 8. Alternative R25-mediated reaction pathway for wild-type *Bs*MazF-catalyzed RNA cleavage.** **(A)** Two-dimensional free-energy surface obtained from QM/MM well-tempered metadynamics simulations, showing the alternative Path 2 connecting the reactant complex (RC) to the product complex (PC) through TS1, IS1, TS4, the R25-neutral intermediate, TS5, IS3, and TS6. This pathway diverges from the principal substrate-assisted pathway after IS1 through proton transfer involving R25, before rejoining Path 1 at IS3 and proceeding through TS6 to PC. The corresponding one-dimensional free-energy profile is shown above the surface. **(B)** Evolution of the key reacting distances, $P\text{-}O_{\text{nuc}}$, $P\text{-}O_{\text{lg}}$, $H\text{-}O_{\text{nuc}}$, and $H\text{-}O_{\text{lg}}$, along Path 2. Vertical lines indicate the positions of RC, TS1, IS1, TS4, the R25-neutral intermediate, TS5, IS3, TS6, and PC along the reaction pathway; shaded regions represent the standard deviation of the sampled distances. **(C)** Representative structures of the stationary points along Path 2, shown sequentially as RC → TS1 → IS1 → TS4 → R25-neutral → TS5 → IS3 → TS6 → PC. The corresponding $P\text{-}O_{\text{nuc}}$ and $P\text{-}O_{\text{lg}}$ distances are indicated for each structure.

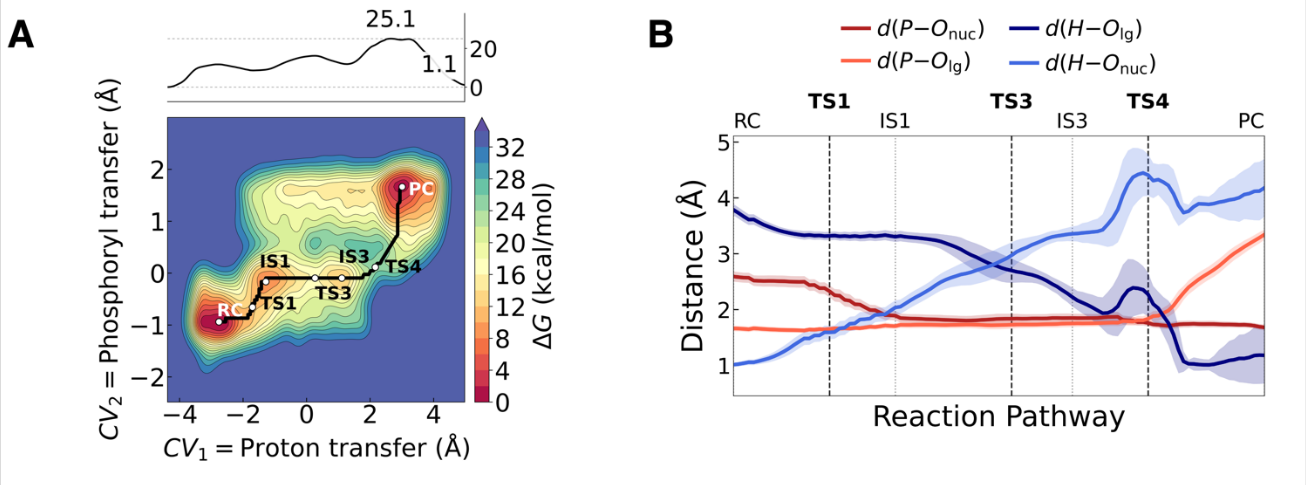


**Supplementary Figure 9. Higher-energy alternative reaction pathway sampled by the T48A *Bs*MazF variant. (A)** Two-dimensional free-energy surface obtained from QM/MM well-tempered metadynamics simulations, showing the alternative T48A pathway connecting the reactant complex (RC) to the product complex (PC) through TS1, IS1, TS3, IS3, and TS4. The corresponding one-dimensional free-energy profile is shown above the surface. This pathway reaches a maximum free energy of 25.1 kcal $mol^{-1}$ at TS4, substantially higher than the principal T48A pathway. **(B)** Evolution of the key reacting distances, $P\text{-}O_{nuc}$, $P\text{-}O_{lg}$, $H\text{-}O_{nuc}$, and $H\text{-}O_{lg}$, along the alternative pathway. Vertical lines indicate the positions of RC, TS1, IS1, TS3, IS3, TS4, and PC, and shaded regions represent the standard deviation of the sampled distances. The corresponding average geometrical parameters and relative free energies are reported in **Supplementary Table 2**.

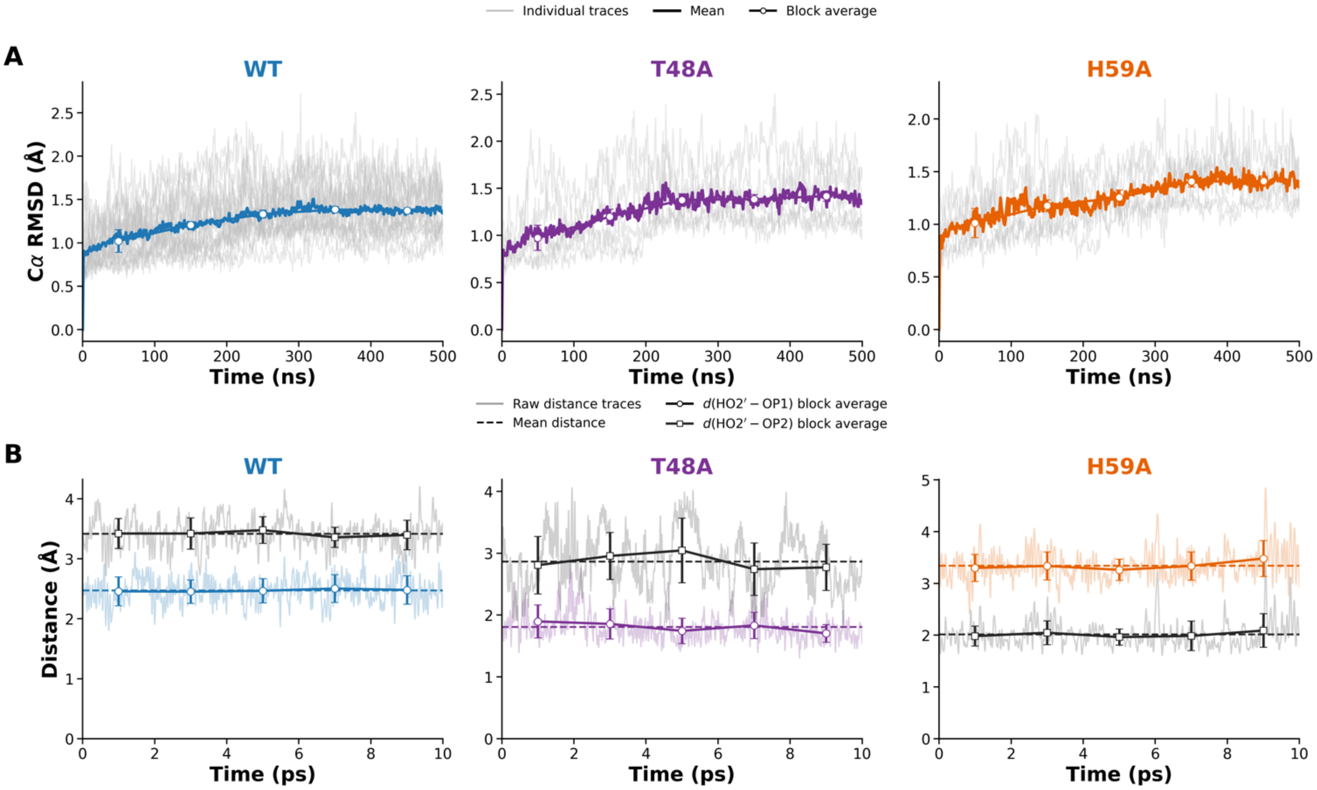


**Supplementary Figure 10**. **Convergence analysis of the conventional MD and QM/MM-MD simulations.** (**A**) Convergence of the conventional MD simulations for WT, T48A, and H59A *Bs*MazF, assessed from the time evolution of the Cα-atom root mean square deviations (RMSD) during our simulations. Gray lines show the individual trajectories, colored lines show the overall mean, and symbols with error bars indicate block averages. (**B**) Convergence of the 10 ps QM/MM-MD equilibration trajectories, assessed from the time evolution of the key catalytic distances *d*(HO2′−OP1) d(HO2′−OP1) and *d*(HO2′−OP2)d(HO2′ −OP2) for WT, T48A, and H59A *Bs*MazF (for the definition of the distances, see **Supplementary Figure 6**). Dashed lines indicate the mean values and symbols with error bars indicate block averages.

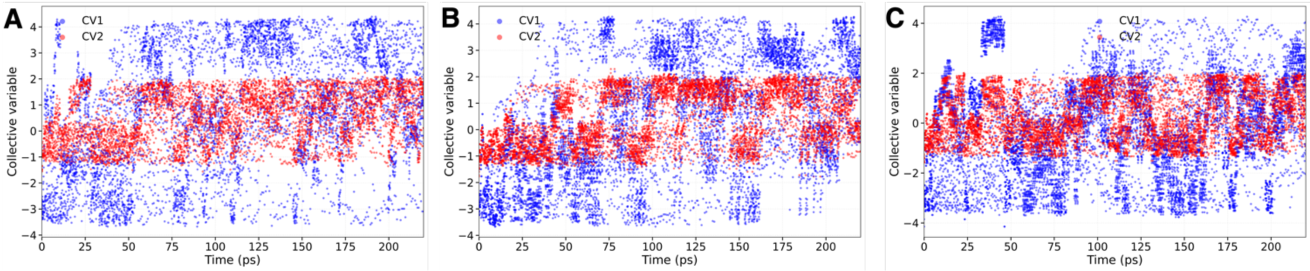


**Supplementary Figure 11. Convergence assessment of the QM/MM well-tempered metadynamics simulations** (Barducci et al., 2008; Laio & Parrinello, 2002; Mahdizadeh et al., 2022). Evolution of CV1 (blue), describing proton transfer $[d(O_{nuc}–H) − d(O_{lg}–H)]$, and CV2 (red), describing phosphoryl transfer $[d(P–O_{lg}) − d(P–O_{nuc})]$, along approximately 220 ps metadynamics trajectories for (**A**) wild-type, (**B**) T48A, and (**C**) H59A *Bs*MazF. Repeated sampling of the relevant CV regions was used to assess convergence.

### Supplementary Tables

**Supplementary Table 1. Key distances (Å) and free-energy values along the most relevant points during the minimum free energy pathway (MFEP) of the wild-type *Bs*MazF-catalyzed reaction**.[a]

| State | CV1 | CV2 | $P–O_{nuc}$ | $P–O_{lg}$ | $O_{nuc}–H$ | $O_{lg}–H$ | ΔG |
|---|---|---|---|---|---|---|---|
| **Path 1** | | | | | | | |
| RC | −2.63 | −0.93 | 2.59 ± 0.09 | 1.67 ± 0.05 | 1.03 ± 0.04 | 3.65 ± 0.10 | 0.0 |
| TS1 | −1.86 | −0.58 | 2.26 ± 0.11 | 1.69 ± 0.05 | 1.47 ± 0.15 | 3.31 ± 0.12 | 12.5 |
| IS1 | −1.22 | −0.09 | 1.86 ± 0.08 | 1.75 ± 0.06 | 2.14 ± 0.14 | 3.34 ± 0.10 | 2.8 |
| TS2 | −0.45 | −0.09 | 1.82 ± 0.08 | 1.76 ± 0.06 | 2.64 ± 0.20 | 3.10 ± 0.25 | 11.4 |
| IS2 | 1.09 | 0.12 | 1.76 ± 0.07 | 1.88 ± 0.09 | 3.37 ± 0.24 | 2.28 ± 0.26 | 0.7 |
| TS3 | 1.09 | 0.76 | 1.75 ± 0.11 | 2.55 ± 0.17 | 3.84 ± 0.32 | 2.76 ± 0.33 | 14.5 |
| IS3 | 1.38 | 1.74 | 1.64 ± 0.09 | 3.36 ± 0.09 | 2.92 ± 0.88 | 1.56 ± 0.92 | 4.7 |
| TS6 | 2.22 | 1.67 | 1.67 ± 0.06 | 3.34 ± 0.09 | 3.34 ± 0.26 | 1.09 ± 0.23 | 7.50 |
| PC | 4.04 | 0.90 | 1.78 ± 0.08 | 2.67 ± 0.11 | 5.04 ± 0.11 | 0.99 ± 0.04 | −1.4 |
| **Path 2** | | | | | | | |
| RC | −2.63 | −0.93 | 2.59 ± 0.09 | 1.67 ± 0.05 | 1.03 ± 0.04 | 3.65 ± 0.10 | 0.0 |
| TS1 | −1.86 | −0.58 | 2.26 ± 0.11 | 1.69 ± 0.05 | 1.47 ± 0.15 | 3.31 ± 0.12 | 12.5 |
| IS1 | −1.22 | −0.09 | 1.86 ± 0.08 | 1.75 ± 0.06 | 2.14 ± 0.14 | 3.34 ± 0.10 | 2.8 |
| TS4 | −1.29 | 0.61 | 1.67 ± 0.04 | 2.25 ± 0.13 | 2.32 ± 0.13 | 3.59 ± 0.11 | 16.1 |
| R25-Neutral | −1.50 | 1.04 | 1.67 ± 0.04 | 2.68 ± 0.11 | 2.38 ± 0.18 | 3.90 ± 0.17 | 13.1 |
| TS5 | −0.73 | 1.11 | 1.69 ± 0.06 | 2.78 ± 0.11 | 2.85 ± 0.40 | 3.56 ± 0.41 | 18.9 |
| IS3 | 1.38 | 1.74 | 1.64 ± 0.09 | 3.36 ± 0.09 | 2.92 ± 0.88 | 1.56 ± 0.92 | 4.7 |
| TS6 | 2.22 | 1.67 | 1.67 ± 0.06 | 3.34 ± 0.09 | 3.34 ± 0.26 | 1.09 ± 0.23 | 7.50 |
| PC | 4.04 | 0.90 | 1.78 ± 0.08 | 2.67 ± 0.11 | 5.04 ± 0.11 | 0.99 ± 0.04 | −1.4 |

[a] All distances are reported in Å as the mean ± standard deviation over configurations sampled within ±0.2 Å in both CV1 and CV2 around the corresponding point along the minimum free-energy pathway. All relative free energies (ΔG) are reported in kcal $mol^{-1}$, and are calculated at the PBE-D3/def2-SVPD (Grimme et al., 2010; Perdew et al., 1996; Rappoport & Furche, 2010; Weigend & Ahlrichs, 2005) level of theory.

**Supplementary Table 2. Key distances (Å) and free-energy values along the most relevant points during the minimum free energy pathway (MFEP) of the T48A *Bs*MazF-catalyzed reaction**.[a]

| State | CV1 | CV2 | $P–O_{nuc}$ | $P–O_{lg}$ | $O_{nuc}–H$ | $O_{lg}–H$ | ΔG |
|---|---|---|---|---|---|---|---|
| **Path 1** | | | | | | | |
| RC | −2.78 | −0.93 | 2.59 ± 0.09 | 1.66 ± 0.05 | 1.01 ± 0.04 | 3.79 ± 0.10 | 0.0 |
| TS1 | −1.73 | −0.68 | 2.33 ± 0.11 | 1.65 ± 0.04 | 1.59 ± 0.12 | 3.32 ± 0.07 | 11.8 |
| IS1 | −1.26 | −0.19 | 1.89 ± 0.08 | 1.70 ± 0.05 | 2.04 ± 0.13 | 3.30 ± 0.09 | 8.6 |
| TS2 | −0.81 | −0.03 | 1.78 ± 0.08 | 1.76 ± 0.07 | 2.44 ± 0.16 | 3.24 ± 0.14 | 16.2 |
| IS2 | −0.44 | −0.01 | 1.77 ± 0.08 | 1.76 ± 0.07 | 2.61 ± 0.22 | 3.05 ± 0.24 | 11.9 |
| PC | 3.00 | 1.66 | 1.68 ± 0.05 | 3.34 ± 0.09 | 4.18 ± 0.52 | 1.18 ± 0.50 | 1.1 |
| **Path 2** | | | | | | | |
| RC | −2.78 | −0.93 | 2.59 ± 0.09 | 1.66 ± 0.05 | 1.01 ± 0.04 | 3.79 ± 0.10 | 0.0 |
| TS1 | −1.73 | −0.68 | 2.33 ± 0.11 | 1.65 ± 0.04 | 1.59 ± 0.12 | 3.32 ± 0.07 | 11.8 |
| IS1 | −1.26 | −0.19 | 1.89 ± 0.08 | 1.70 ± 0.05 | 2.04 ± 0.13 | 3.30 ± 0.09 | 8.6 |
| TS3 | 0.26 | −0.09 | 1.84 ± 0.09 | 1.73 ± 0.07 | 2.97 ± 0.23 | 2.70 ± 0.22 | 16.2 |
| IS3 | 1.11 | −0.09 | 1.85 ± 0.08 | 1.75 ± 0.06 | 3.36 ± 0.13 | 2.23 ± 0.17 | 11.9 |
| TS4 | 2.16 | 0.12 | 1.76 ± 0.06 | 1.84 ± 0.08 | 4.41 ± 0.37 | 2.27 ± 0.39 | 25.1 |
| PC | 3.00 | 1.66 | 1.68 ± 0.05 | 3.34 ± 0.09 | 4.18 ± 0.52 | 1.18 ± 0.50 | 1.1 |

[a] All distances are reported in Å as the mean ± standard deviation over configurations sampled within ±0.2 Å in both CV1 and CV2 around the corresponding point along the minimum free-energy pathway. All relative free energies (ΔG) are reported in kcal $mol^{-1}$, and are calculated at the PBE-D3/def2-SVPD (Grimme et al., 2010; Perdew et al., 1996; Rappoport & Furche, 2010; Weigend & Ahlrichs, 2005) level of theory.

**Supplementary Table 3. Key distances (Å) and free-energy values along the most relevant points during the minimum free energy pathway (MFEP) of the H59A *Bs*MazF-catalyzed reaction**.[a]

| State | CV1 | CV2 | $P–O_{nuc}$ | $P–O_{lg}$ | $O_{nuc}–H$ | $O_{lg}–H$ | ΔG |
|---|---|---|---|---|---|---|---|
| RC | −3.23 | −0.95 | 2.62 ± 0.14 | 1.68 ± 0.06 | 0.97 ± 0.03 | 4.21 ± 0.17 | 0.0 |
| TS1 | −1.82 | −0.59 | 2.27 ± 0.15 | 1.69 ± 0.05 | 1.49 ± 0.17 | 3.31 ± 0.07 | 14.1 |
| IS1 | −1.25 | −0.10 | 1.86 ± 0.11 | 1.77 ± 0.08 | 2.05 ± 0.17 | 3.31 ± 0.08 | 9.0 |
| TS2 | −0.33 | −0.03 | 1.85 ± 0.09 | 1.81 ± 0.11 | 2.97 ± 0.33 | 3.30 ± 0.27 | 16.1 |
| IS2 | 0.94 | −0.03 | 1.82 ± 0.10 | 1.82 ± 0.10 | 3.39 ± 0.26 | 2.45 ± 0.30 | 11.6 |
| TS3 | 0.52 | 0.39 | 1.76 ± 0.06 | 2.15 ± 0.19 | 3.73 ± 0.36 | 3.22 ± 0.40 | 16.0 |
| PC | 0.45 | 1.60 | 1.68 ± 0.05 | 3.28 ± 0.15 | 4.19 ± 0.18 | 3.75 ± 0.20 | 13.7 |

[a] All distances are reported in Å as the mean ± standard deviation over configurations sampled within ±0.2 Å in both CV1 and CV2 around the corresponding point along the minimum free-energy pathway. All relative free energies (ΔG) are reported in kcal $mol^{-1}$, and are calculated at the PBE-D3/def2-SVPD (Grimme et al., 2010; Perdew et al., 1996; Rappoport & Furche, 2010; Weigend & Ahlrichs, 2005) level of theory.
